# Neomorphic PAX3::FOXO1 Hubs Suppress Myogenic and Activate Oncogenic Gene Expression in Alveolar Rhabdomyosarcoma

**DOI:** 10.64898/2026.12.13.772742

**Authors:** Yanghao Zhong, Michael Di Martino, Claire J. LeBlanc, Jiamin Guo, Barun Kumar Maity, Ting-Yu Wang, Qinyu Han, Shawn Yoshida, Max V. Staller, Tsui-Fen Chou, Shasha Chong

## Abstract

The oncogenic fusion transcription factor PAX3::FOXO1 (P3F) rewires gene expression in alveolar rhabdomyosarcoma (aRMS), but how it exerts opposing effects on myogenic and oncogenic transcriptional programs remains unclear. Here, we show that endogenous P3F forms high-concentration hubs at its target genes in aRMS cells through multivalent interactions mediated by its intrinsically disordered region (IDR). Neither parental protein exhibits this hub-forming ability. P3F hubs average ∼120 nm in diameter, preferentially enrich Ser5-phosphorylated RNA polymerase II, and promote transcriptional activation. Live-cell single-molecule imaging reveals that hub formation stabilizes P3F binding to chromatin. Using PhaseID, we find that the P3F IDR engages a substantially broader multivalent interactome than the PAX3 IDR. We develop Phase-separation-induced Endogenous hub Amplification (PhasEAmp) to induce IDR condensation at endogenous transcription factor hubs. Enhancing P3F hub formation with PhasEAmp suppresses myogenic gene expression while activating oncogenic transcriptional programs, linking this neomorphic property of P3F to its opposing transcriptional effects.

## Introduction

Rhabdomyosarcoma is the most common soft tissue sarcoma of childhood and adolescence, which remains poorly managed with standard treatments, with the 5-year survival rate below 30% for high-risk patients^1^. While there is an urgent need for new and effective therapeutic strategies, a major barrier to developing targeted therapies is the limited molecular-level understanding of rhabdomyosarcoma pathogenesis. Among the two major subtypes of rhabdomyosarcoma, alveolar rhabdomyosarcoma (aRMS) is the more aggressive form. 60% of aRMS cases bear a signature genetic change, chromosomal translocation t(2;13)(q35;q14), which results in the production of an oncogenic transcription factor (TF) PAX3::FOXO1 (hereafter P3F) that fuses in-frame PAX3 and FOXO1^2^, two TFs with distinct biological functions in healthy human cells^3,4^. PAX3 plays important roles in tissue development and myogenesis^3^, whereas FOXO1 is essential for glycogenesis and gluconeogenesis^5,6^. P3F is known to profoundly rewire myogenic transcription^7,8^ and is thought to drive the oncogenic transcriptional program underlying the aRMS phenotype, making it an attractive target for drug development^9,10^. However, little progress has been made in therapeutically targeting P3F because the molecular mechanisms underlying its function remain poorly understood.

A key unresolved question is how P3F executes transactivation. Like all mammalian TFs, its acquired transactivation domain from the gene fusion event is an intrinsically disordered region (IDR) that is not amenable to conventional structure-function analysis. How IDRs mediate specific protein-protein interactions that enable transactivation has been an enigma for decades and has only recently begun to unravel. We and others have shown that dynamic, multivalent, and selective interactions occur between TF IDRs, which mediate the formation of local high-concentration “hubs” or “condensates” that play an essential role in their transactivation functions and can lead to liquid-liquid phase separation under specific conditions^11–14^. In particular, using live-cell single-molecule imaging, we showed that endogenous EWS::FLI1, an oncogenic fusion TF, forms pathological hubs at target genes through IDR-mediated interactions, thereby driving oncogenic transcriptional dysregulation in Ewing sarcoma^13,15^. Transcriptional hub formation has also been implicated in many other diseases, including neurodegenerative disorders and cancers^16–22^.

We hypothesize that P3F similarly forms hubs at target genes in aRMS cells through multivalent IDR-IDR interactions and that this behavior contributes to its oncogenic transcriptional activity. In this study, we tested this hypothesis by combining quantitative and single-molecule imaging, CRISPR-mediated genome editing, novel chemogenic tools, and a suite of functional assays. We found that endogenous P3F forms hubs at target genes in aRMS cells through homotypic IDR-IDR interactions and that hub formation is a neomorphic property of P3F that is absent from its parental proteins. We characterized the dimensions, dynamics, and composition of P3F hubs using quantitative and single-molecule imaging approaches, revealing functional roles for these hubs in stabilizing P3F binding to chromatin, recruiting essential transcriptional coregulators, and facilitating transcription initiation. We further applied our recently developed method, phase-separation-induced interactome detection (PhaseID)^23^, to characterize the multivalent interactome of the P3F IDR within its condensates, identifying both known and previously unrecognized P3F interaction partners and revealing distinctive amino acid sequence features among condensate-enriched proteins. Finally, we developed a method to chemically induce TF IDR condensation at endogenous TF hubs and used it to enhance P3F hub formation in its native cellular and genomic contexts. This approach revealed that P3F hub formation regulates transcription in a gene-dependent manner, suppressing myogenic differentiation programs while activating oncogenic pathways associated with aRMS tumorigenesis.

## Results

### Forming IDR-driven puncta is a neomorphic property of P3F

P3F fuses in-frame the first 391 N-terminal amino acids (AA) of PAX3 containing its DNA-binding domain (DBD) and part of its transactivation IDR (AA 290-484; hereafter the PAX3 IDR), and the last 445 C-terminal residues of FOXO1 containing its entire transactivation IDR (AA 211-655; hereafter the FOXO1 IDR) (**Figure 1A**). Applying the IDR predictor DISOPRED3^24^ to P3F, we found that its amino acid sequence outside the PAX3 DBD is largely disordered (AA 290-836; hereafter the P3F IDR). The P3F IDR comprises the FOXO1 IDR and a small portion of the PAX3 IDR (**Figure 1B**). To compare the interaction behavior of P3F fusion with its parental proteins, we overexpressed Halo-tagged P3F, PAX3, or FOXO1 in U2OS cells and visualized each protein’s intracellular distribution by confocal fluorescence microscopy. Since FOXO1 had poor nuclear entry^25^ (**Supplementary figure S1A**), we affixed an SV40 NLS^26^ to FOXO1 to promote its nuclear localization and enable the comparison. We found that P3F, but not wild-type PAX3 or FOXO1, forms discrete puncta in the cell nucleus (**Figure 1C**). We further calculated the coefficient of variation (CV) of fluorescence intensity across the nucleus to quantify puncta formation propensity^27^ and confirmed that P3F has a significantly higher puncta formation ability than PAX3 and FOXO1 (**Figure 1D**). These results suggest that forming puncta in cells is a neomorphic activity of P3F that is not exhibited by its parental proteins (PAX3 and FOXO1).

**Figure 1.**
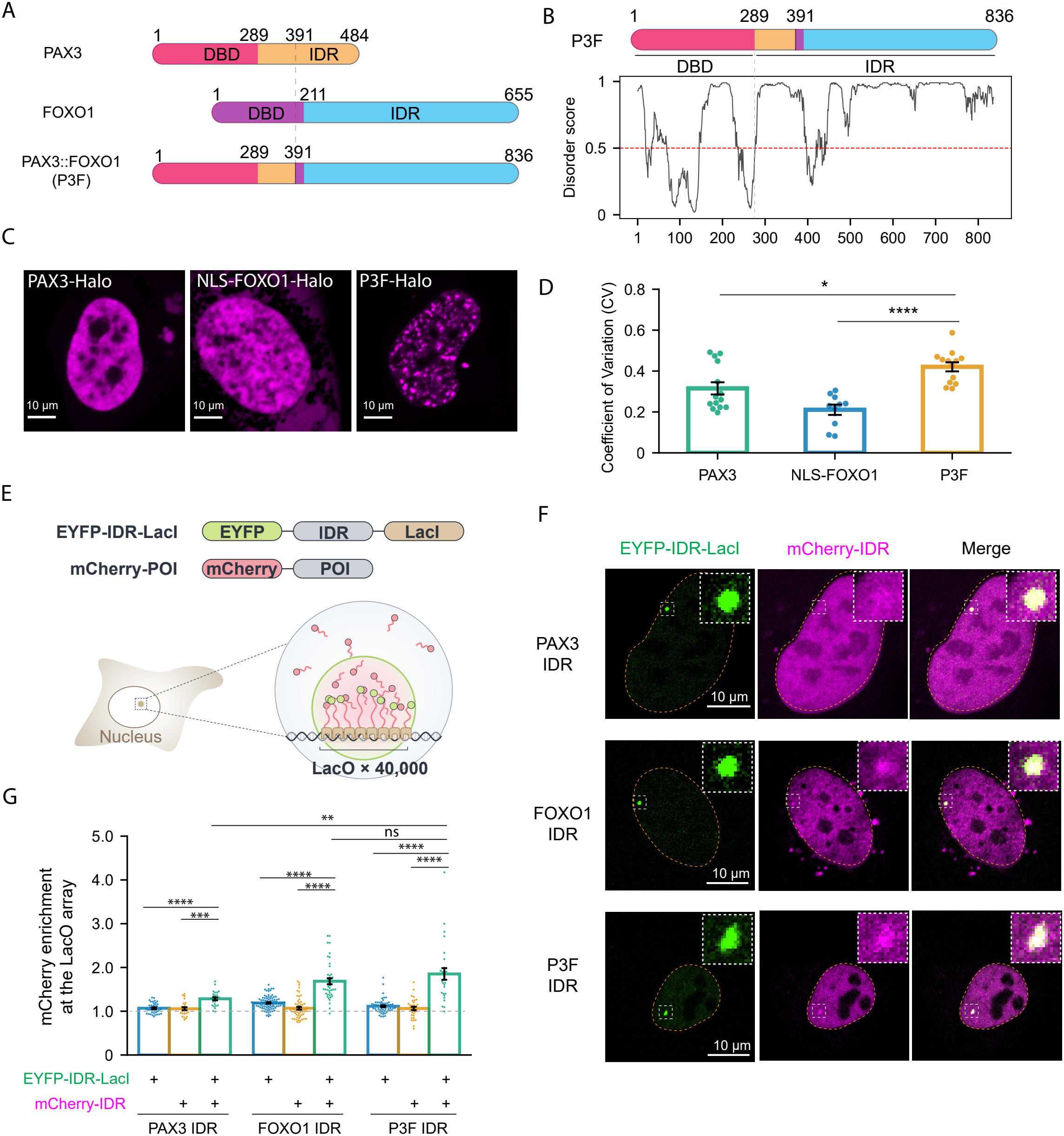
Forming puncta via homotypic IDR-IDR interactions is a property of PAX3::FOXO1 (P3F) that its parental proteins lack. (A) Schematic of the domain structures of PAX3, FOXO1, and P3F. The P3F fusion breakpoint occurs at PAX3 residue 391, joining the PAX3 DNA-binding domain (DBD) and a portion of its intrinsically disordered region (IDR) to a portion of the FOXO1 DBD and the entire FOXO1 IDR. (B) DISOPRED3-predicted disorder scores for P3F. Scores > 0.5 indicate predicted disorder. We assign residues 1-289 as the DBD and residues 290-836 as the IDR of P3F. (C) Representative confocal fluorescence images of U2OS cells expressing Halo-tagged PAX3, FOXO1, or P3F. FOXO1 was fused to a nuclear localization signal (NLS) to promote nuclear localization. Cells were stained with the HaloTag ligand JFX646. (D) Coefficient of variation (CV) of intranuclear fluorescence intensity of PAX3, NLS-FOXO1, or P3F shown in (C). Data are presented as mean ± S.E.M. from 14 cells expressing PAX3, 10 cells expressing NLS-FOXO1, and 13 cells expressing P3F. *, p < 0.05; ****, p < 0.0001. (E) Schematic of the LacO array assay. The U2OS genome contains approximately 40,000 LacO repeats at a single locus. EYFP-IDR-LacI and mCherry-tagged protein of interest (POI) are co-expressed in the LacO-containing U2OS cells. An NLS is fused to each protein to ensure nuclear localization but is not shown in the schematic. Enrichment of mCherry-POI at the LacO array bound by EYFP-IDR-LacI suggests an interaction between the IDR and POI. (F) Representative confocal fluorescence images from the LacO array assay examining homotypic interactions of the PAX3, FOXO1, and P3F IDRs. (G) Quantification of mCherry enrichment at the LacO array in the assay shown in (F), measuring homotypic IDR interactions and corresponding controls. Data are presented as mean ± S.E.M. Number of cells analyzed for each condition, from left to right: N = 41, 24, 27, 90, 57, 42, 57, 33, and 27. **, p < 0.01; ***, p < 0.001; ****, p < 0.0001; ns, not significant. Statistical significance in (D) and (G) was assessed by one-way ANOVA followed by Dunnett’s multiple-comparisons test.

At the molecular level, specific TFs were reported to form local high-concentration hubs via homotypic multivalent interactions of their IDRs^13,28^. We asked whether the IDRs of P3F, PAX3, and FOXO1 engage in such interactions and used our previously established cell imaging assay, the “LacO array assay”^13^, to assess their ability to interact. The LacO array assay exploits a large synthetic array of lac operators (LacOs) incorporated into the genome of U2OS cells^29^ (**Figure 1E**). The LacO array becomes a local high-concentration region for any IDR of interest when we express the IDR fused to lac repressor (LacI) and EYFP in the cell^13^. To measure interactions between the IDR and another protein of interest (POI), we co-expressed the POI labeled with mCherry in the cell. The degree of mCherry fluorescence enrichment at the LacO array bound by EYFP-IDR-LacI is proportional to the IDR-POI interaction affinity. When the POI is identical to the IDR, the assay measures the homotypic interactions of the IDR. We found that the P3F IDR and FOXO1 IDR exhibited significantly stronger homotypic interactions than the PAX3 IDR at the LacO array (**Figure 1F and 1G**). Control experiments confirmed that the detected mCherry enrichment was not due to interactions of mCherry or EYFP-LacI **(Figure 1G and Supplementary figure S1B).** This result suggests that the P3F IDR confers homotypic interaction affinity that the PAX3 IDR lacks, consistent with our detection of intranuclear puncta for P3F but not PAX3, as described above. The involvement of homotypic multivalent IDR interactions in P3F puncta further supports their identification as TF hubs.

### IDR interactions of P3F play a role in its transactivation activity

To investigate whether and how IDR interactions of P3F contribute to its transactivation function, we first generated five N-terminal truncation mutants of the IDR (**Figure 2A**) and compared their homotypic interaction with that of the wild-type P3F IDR. Using the LacO array assay, we observed that the homotypic interaction affinity decreased as we gradually truncated the P3F IDR, with the most significant decrease upon removal of AA 392-510 of P3F followed by a further decrease upon removal of AA 703-771 (**Figure 2B and Supplementary figure S2A**). This result suggests that AA 392-510 and AA 703-771 are two important regions that mediate the homotypic interactions of P3F IDR.

**Figure 2.**
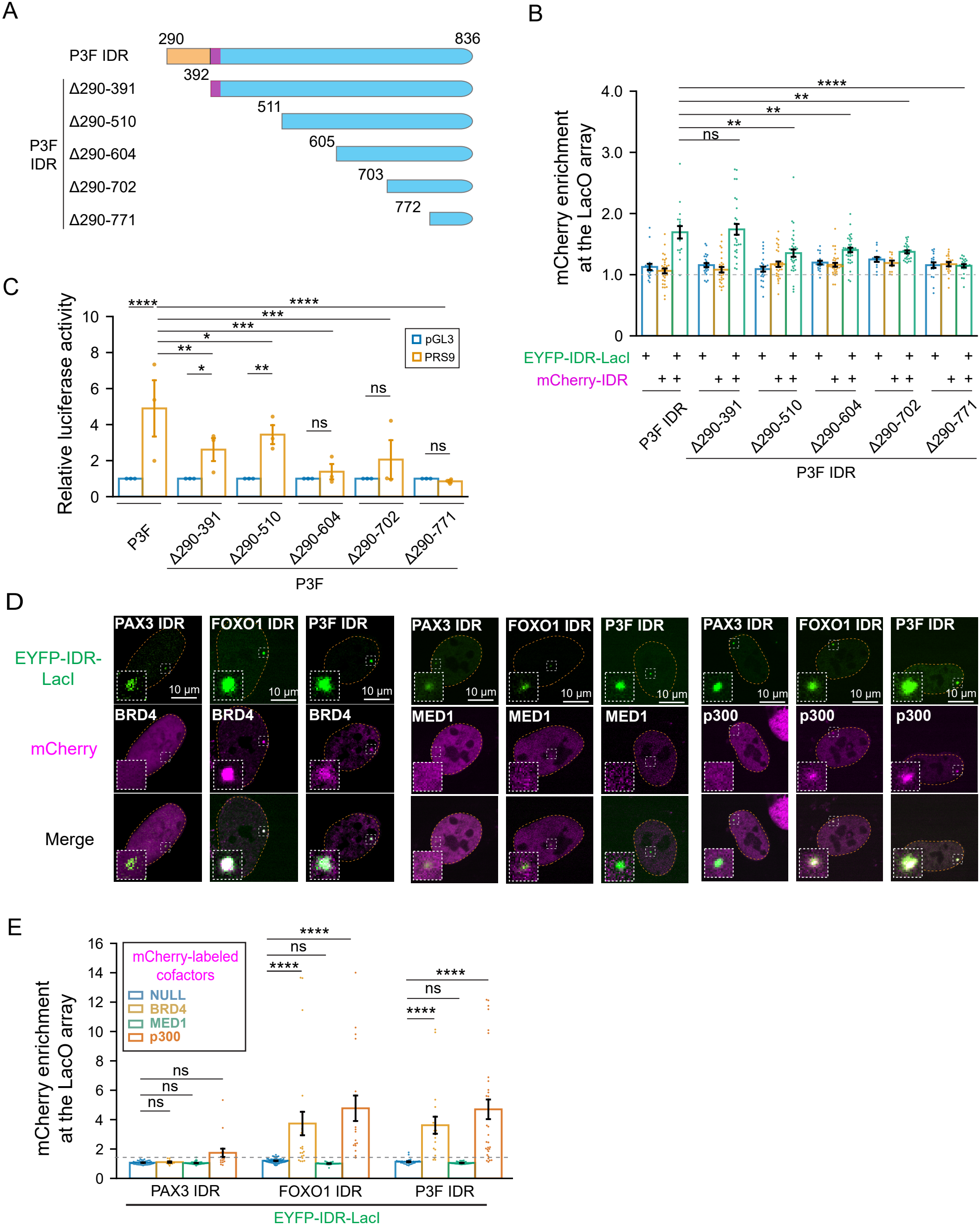
IDR interactions of P3F play a role in its transactivation activity. (A) Schematic of the full-length P3F IDR and its truncated variants. (B) Quantification of mCherry enrichment at the LacO array in LacO array assays examining homotypic interactions of the P3F IDR and its truncated variants. Data are presented as mean ± S.E.M. Number of cells analyzed for each condition, from left to right, N = 19, 33, 17, 24, 28, 29, 26, 30, 34, 19, 33, 36, 14, 12, 28, 19, 20, and 23. Statistical significance was assessed by one-way ANOVA followed by Dunnett’s multiple-comparisons test. **, p < 0.01; ****, p < 0.0001; ns, not significant. (C) Dual-luciferase reporter assay comparing the transactivation abilities of P3F and its IDR-truncated variants. For each variant, luciferase activity from the P3F-responsive PRS9 reporter was normalized to that from the control pGL3 reporter, which lacks a P3F binding sequence. Data from 4 biological replicates are presented as mean normalized activity ± S.E.M. Statistical significance was assessed by two-way ANOVA followed by uncorrected Fisher’s LSD test. *, p < 0.05; **, p < 0.01; ***, p < 0.001; ****, p < 0.0001; ns, not significant. (D) Representative confocal fluorescence images from the LacO array assay examining heterotypic interactions of cofactors (BRD4, MED1, and p300) with the PAX3, FOXO1, or P3F IDR. EYFP-IDR-LacI-NLS was transiently expressed alongside each mCherry-labeled cofactor. (E) Quantification of mCherry enrichment at the LacO array in the assay shown in (D), measuring heterotypic IDR-cofactor interactions. NULL indicates the control condition in which EYFP-IDR-LacI-NLS was co-expressed with mCherry-NLS. Data are presented as mean ± S.E.M. Number of cells analyzed for each condition, from left to right, N = 41, 12, 45, 16, 60, 23, 26, 18, 30, 19, 33, and 31. Statistical significance was assessed by two-way ANOVA followed by Šidák’s multiple-comparisons test. ****, p < 0.0001; ns, not significant.

We next examined how homotypic IDR interactions affect the transactivation activity of P3F using a luciferase reporter assay. The reporter gene promoter contains 6 copies of the PRS9 sequence that is specifically recognized by PAX3 DBD^30^. We co-expressed the reporter with IDR-truncated variants of P3F in HEK293T cells and found that transactivation activity progressively decreased with N-terminal truncation of the P3F IDR, consistent with the corresponding reduction in homotypic interaction affinity measured using the LacO array assay. Notably, removal of AA 290-391 or AA 511-604 of P3F significantly reduced its transactivation activity, suggesting that these two regions play particularly important roles in mediating transactivation (**Figure 2C**).

Together, our results with the P3F IDR variants reveal a positive correlation between homotypic multivalent interactions and transactivation activity, suggesting that these interactions contribute to P3F-mediated transcriptional activation. Notably, the IDR regions that contribute most strongly to homotypic interactions and transactivation are not identical. This difference may reflect a requirement for specific heterotypic interactions, in addition to homotypic IDR interactions, to enable P3F-driven transactivation.

We further used the LacO array assay to investigate functionally relevant heterotypic interactions of the P3F IDR^31^. Notably, p300, a potent transcriptional coactivator and histone acetyltransferase frequently dysregulated in cancer^32,33^, together with BRD4 and MED1, key regulators associated with oncogenic super-enhancers^11^, has been reported to co-occupy P3F-established super-enhancers^31^. Moreover, p300 and BRD4 have been identified as direct P3F interactors *in cellulo*^31,32^. We therefore examined whether p300, BRD4, and MED1 interact with P3F through its IDR and compared these heterotypic interactions with those mediated by the IDRs of PAX3 and FOXO1. We found that p300 and BRD4, but not MED1, interact with the P3F IDR and the FOXO1 IDR, and none of the coregulators interact with the PAX3 IDR (**Figures 2D-E**). This result suggests that P3F fusion confers IDR-mediated heterotypic interactions with selective transcriptional cofactors that PAX3 does not engage.

We also asked whether the IDR-mediated heterotypic interactions enable P3F to engage core regulatory TFs in aRMS, including MYOD1, MYOG, and MYCN, which coordinate with P3F at super enhancers to establish autoregulatory feed-forward circuits that maintain aRMS cell identity^31^. Interestingly, MYCN, but not MYOD1 or MYOG, was significantly enriched at the LacO array bound by P3F IDR-LacI (**Supplementary figure S2B**). This finding raised the possibility that the P3F DBD contributes to interactions with a subset of heterotypic partners that cannot be detected using the LacO array assay, which involved only the P3F IDR.

To examine this possibility, we co-expressed EYFP-labeled full-length P3F and mCherry-labeled POI in U2OS cells, visualized their intracellular distributions by confocal fluorescence microscopy, and assessed their colocalization (**Supplementary figure S2C**). MED1, MYCN, MYOD1, and MYOG were each enriched at many individual P3F hubs, though the signal-to-noise ratio was limited because P3F was also distributed outside the hubs. After averaging two-color images centered on hundreds of P3F hubs, enrichment of MED1, MYCN, MYOD1, and MYOG became clearly visible at the hubs (**Supplementary figure S2D**), supporting their associations with P3F. Although binding of these TFs to nearby genomic loci, in addition to protein-protein interactions, could also contribute to their apparent colocalization with P3F hubs, distinguishing this possibility will require future experiments. Together with the LacO array assay results, these findings suggest that the IDR and DBD of P3F contribute to interactions with distinct subsets of P3F partners. The high local concentrations of P3F within its hubs may facilitate these functionally relevant interactions.

### Endogenous P3F forms transcriptional hubs at target gene loci in aRMS cells

To visualize the interaction behavior of P3F in its native cellular context, we used CRISPR/Cas9-mediated genome editing^34^ to label endogenous P3F with a HaloTag at its C-terminus in Rh30 cells, a patient-derived, P3F fusion-positive aRMS cell line^35^. Using western blotting, we confirmed that endogenous P3F-Halo in the clonal knock-in cell line is expressed at a level comparable to that of endogenous P3F in wild-type Rh30 cells (**Figure 3A**). Labeling the IDR-containing protein at its native expression level is essential, as overexpression may promote self-aggregation and lead to aberrant behavior^13,36^. To ensure that HaloTag knock-in did not disrupt P3F function, we confirmed by luciferase reporter assay that P3F-Halo exhibits transactivation activity comparable to wild-type P3F (**Supplementary figure S3A**). Furthermore, we verified that the knock-in Rh30 cells had similar anchorage-independent proliferation ability and, therefore, the malignant transformation phenotype as wild-type Rh30 cells using the polyHEMA^37,38^ (**Supplementary figure S3B**) and soft agar colony formation assays (**Supplementary figure S3C**). Together, these results suggest that endogenous P3F-Halo in the knock-in Rh30 cells retains its native expression level and oncogenic transcriptional activity.

**Figure 3.**
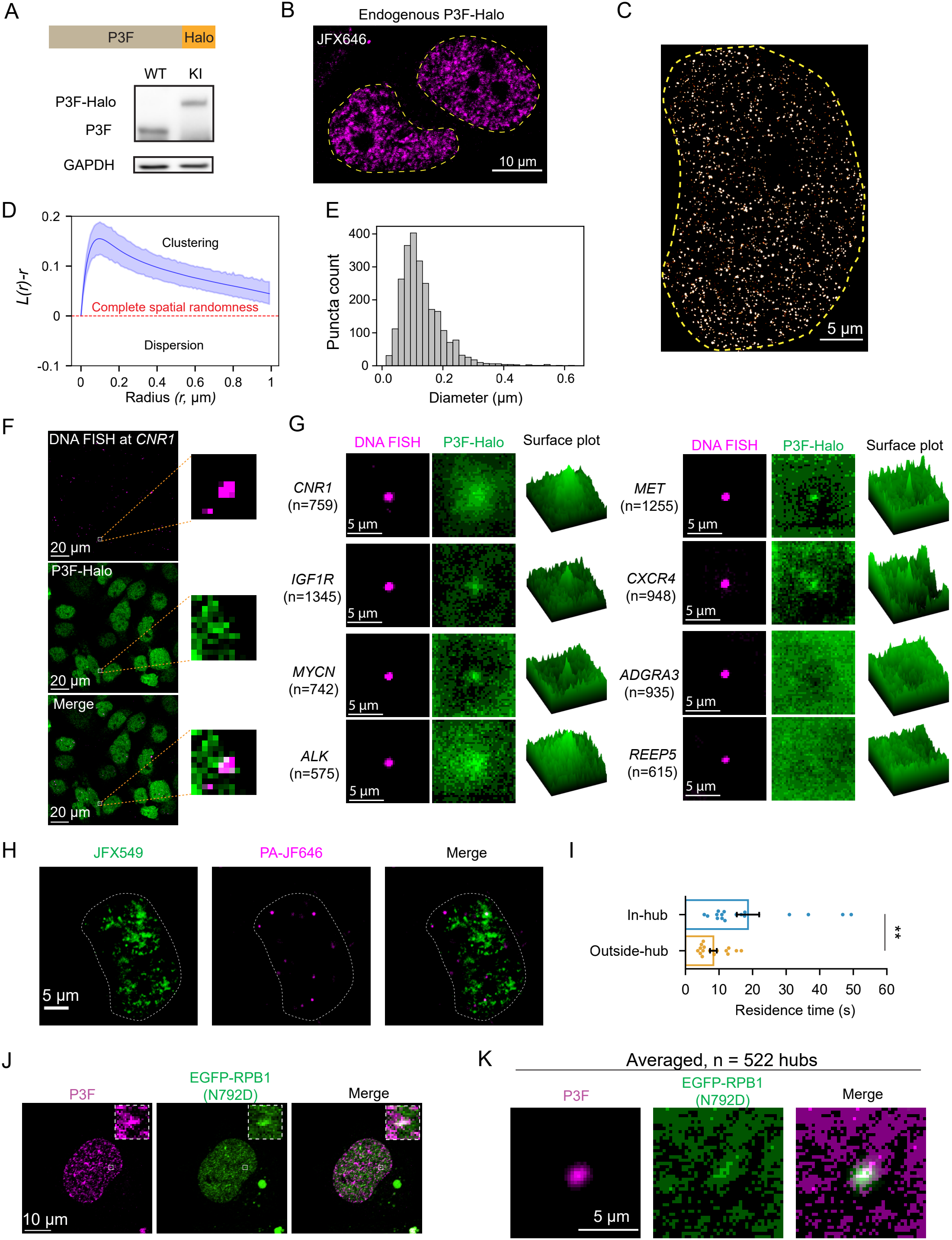
Endogenous P3F forms transcriptional hubs at target gene loci in aRMS cells. (A) Western blot confirming successful HaloTag knock-in (KI) at the endogenous P3F locus in Rh30 cells. The KI clone showed the expected band shift corresponding to the molecular weight of HaloTag. Endogenous P3F-Halo in KI Rh30 cells is expressed at a level comparable to endogenous P3F in wild-type (WT) Rh30. GAPDH serves as a loading control. (B-C) Confocal fluorescence microscopy (B) and PALM microscopy (C) images showing that endogenous P3F-Halo forms discrete puncta in the nuclei of knock-in Rh30 cells. Cells were stained with the HaloTag ligand JFX646 in (B) and PA-JF549 in (C), each at 200 nM. Nuclear boundaries are indicated by yellow dashed contours. (D) Ripley’s *L(r)* -*r* versus *r* plot calculated from PALM images such as that shown in (C) indicates that P3F (blue line) exhibits greater spatial clustering than expected under complete spatial randomness (red dashed line). 21 cells were analyzed. Shaded regions represent 95% confidence intervals. (E) Distribution of P3F punctum diameters derived from the PALM image shown in (C). Effective punctum diameters were determined by clustering the photoblinking-corrected localizations with DBSCAN. (F) Representative confocal fluorescence images showing Red650-labeled DNA FISH targeting the *CNR1* gene and endogenous P3F-Halo labeled with 200 nM JFX549 Halo ligand in P3F-Halo knock-in Rh30 cells. Zoomed-in views show the region surrounding a single *CNR1* locus, with modest enrichment of P3F at the gene locus. (G) Averaged two-color images centered at individual gene loci from cells imaged as in (F). P3F-Halo was enriched at six P3F target genes, *CNR1, IGF1R, MYCN, ALK, MET,* and *CXCR4*, but not at two non-target genes, *ADGRA3* and *REEP5*. n indicates the number of gene loci analyzed in each DNA FISH experiment. (H) Snapshot of a two-color movie of endogenous P3F-Halo in a knock-in Rh30 cell nucleus, where P3F-Halo is labeled with 100 nM JFX549 and 20 nM PA-JF646 HaloTag ligands. We perform single-molecule tracking (SMT) of the PA-JF646-labeled P3F in and outside its hubs shown in the JFX549 channel. Nuclear boundaries are indicated by white dashed contours. (I) P3F exhibits longer chromatin-binding residence times within its hubs than outside the hubs. Data are presented as mean ± S.E.M. 17 cells from 4 independent imaging sessions were analyzed for each condition. Statistical significance was assessed by paired Student’s t-test. **, p < 0.01. (J) Live cell fluorescence images showing enrichment of RPB1 at endogenous P3F hubs. P3F-Halo knock-in Rh30 cells stably expressing EGFP-tagged RPB1 (N792D) were labeled with 200 nM JFX646 HaloTag ligand. Zoomed-in views show the region surrounding a single P3F hub and EGFP-RPB1 (N792D) enrichment at the hub. (K) Averaged two-color images centered at individual P3F hubs. EGFP-RPB1 (N792D) was enriched at the P3F hubs. n indicates the number of P3F hubs analyzed.

Using confocal fluorescence microscopy, we found that endogenous P3F-Halo exhibits an uneven distribution, forming discrete puncta in the nucleus of Rh30 cells (**Figure 3B**). This is consistent with our observation for overexpressed P3F-Halo in U2OS cells (**Figure 1C**). We further characterized the intranuclear distribution of endogenous P3F-Halo using super-resolution microscopy based on single-molecule detection, photoactivated localization microscopy (PALM)^39^. We stained the knock-in Rh30 cells with the photoactivatable HaloTag ligand PA-JF549^40^ and achieved a spatial resolution of 20 nm under our PALM imaging settings^15^. Using PALM, we confirmed that endogenous P3F-Halo forms numerous puncta in the Rh30 cell nucleus (**Figure 3C**). We quantified protein spatial distribution using Ripley’s L function, *L*(*r*), a spatial statistic that assesses whether point distributions are random, dispersed, or clustered at a spatial scale defined by the radius *r*^41^. Specifically, we plotted *L*(*r*) − *r* as a function of *r* for the localizations of P3F. Under complete spatial randomness, *L*(*r*) − *r* is expected to be 0, whereas positive values indicate spatial clustering. P3F localizations showed a pronounced positive deviation from 0, demonstrating a significantly clustered distribution (**Figure 3D**). We next identified individual P3F hubs in the photoblinking-corrected PALM image and calculated their effective diameters using density-based spatial clustering of applications with noise (DBSCAN)^15,42^(**Figure 3E**). The resulting hub diameter distributions from 21 cells showed small cell-to-cell variations and revealed an average diameter of 117 nm (**Supplementary figure S3D**). Together, these findings reaffirm that P3F exhibits neomorphic hub formation behavior in its native cellular environment.

We then asked whether endogenous P3F forms hubs at its target genes by examining the spatial relationship between P3F hubs and specific gene loci. Specifically, we performed simultaneous confocal imaging of P3F-Halo and 3D DNA FISH targeting genes previously reported to be regulated by P3F, including *CNR1*^43^, *IGF1R*^44^, *MYCN*, *ALK*^31^, *MET*^45^ and *CXCR4*^46^. Interestingly, DNA FISH identified multiple copies of each target gene per cell, suggesting increased copy number of these genes in Rh30 cells, a common feature of cancer genomes (**Figure 3F**). In contrast, in normal human stromal cells HS-5, the same FISH probes identified the expected two copies of each target gene, confirming probe specificity (**Supplementary figure S3E**). Although P3F enrichment was detectable at many individual gene loci, the dense distribution of intranuclear P3F hubs made it difficult to clearly visualize enrichment at a single gene locus. By averaging two-color images centered on hundreds to more than 1000 loci per gene, we substantially improved the signal-to-noise ratio. We found that all six P3F target genes showed P3F enrichment at their loci, whereas no enrichment was observed for two control genes, *ADGRA3* and *REEP5*, which are not regulated by P3F (**Figure 3G**). These results indicate that endogenous P3F forms hubs specifically at its target genes.

We next investigated the functional impact of P3F hub formation. Specifically, we hypothesized that P3F hubs stabilize its binding to chromatin, thereby facilitating P3F-mediated gene activation. We tested this hypothesis by measuring the binding residence times of P3F within and outside its hubs using our previously established single-molecule tracking (SMT) method^13,15^. Briefly, we stained the P3F-Halo knock-in cells with two HaloTag ligands: JFX549 at a high concentration (100 nM) to visualize P3F hubs and photoactivatable PA-JF646 at a low concentration (20 nM) to track the chromatin binding and dissociation of individual P3F molecules (**Figure 3H**). SMT revealed average P3F binding residence times of 18.6 s within the hubs and 8.4 s outside the hubs (**Figure 3I**). Our finding that P3F exhibits longer binding residence times within its hubs suggests that the hubs stabilize P3F binding to chromatin. The prolonged binding likely facilitates P3F-driven transactivation.

We further asked whether endogenous P3F hubs are associated with active transcription by simultaneously imaging P3F and RNA polymerase II (Pol II), which transcribes protein-coding genes and often localizes to sites of active transcription^47,48^. To image Pol II at its native expression levels, we exploited the *α*-amanitin-resistant mutant of the largest catalytic subunit of Pol II, RPB1 (N792D), which is known to replace the endogenous RPB1 in cells cultured in the *α*-amanitin selection medium^49^. We tagged RPB1 (N792D) with EGFP, introduced the fusion into the knock-in Rh30 cells by PiggyBac/Transposase system, and selected cells stably expressing EGFP-RPB1 (N792D) using *α*-amanitin. Western blotting showed that under *α*-amanitin treatment, endogenous wild-type RPB1 was degraded and EGFP-RPB1 (N792D) was expressed at near-endogenous levels (**Supplementary figure S3F**). Thus, enrichment of EGFP signals largely represents active transcription sites. We simultaneously imaged EGFP-RPB1 (N792D) and endogenous P3F-Halo in live cells. After averaging images centered on hundreds of P3F hub loci, enrichment of EGFP-RPB1 (N792D) was clearly visible at the hubs (**Figures 3J-K**), suggesting that many endogenous P3F hubs are sites of active transcription.

Phosphorylation of the heptad repeats within the C-terminal domain (CTD) of RPB1 constitutes a dynamic and stage-specific code that regulates distinct phases of transcription^50^. For example, phosphorylation of Ser5 within CTD heptad repeats is associated primarily with transcription initiation, while Ser2 phosphorylation plays a major role in transcription elongation^51^. We asked whether endogenous P3F hubs preferentially recruit Pol II bearing specific RPB1 CTD phosphorylation states. To address this question, we simultaneously visualized endogenous P3F-Halo in the knock-in Rh30 cells and immunostained total endogenous RPB1 or RPB1 phosphorylated at Ser5 or Ser2 of the CTD heptad repeats (p-Ser5 or p-Ser2). After averaging images centered on hundreds of P3F hub loci, we found that total RPB1 and p-Ser5 immunofluorescence signals were significantly enriched at the hubs, whereas the p-Ser2 signal was not (**Supplementary figures S3G-H**). These results suggest that P3F hubs selectively recruit Ser5-phosphorylated RPB1, supporting a role for these hubs in transcription initiation.

### IDR interactions of P3F are important for endogenous gene activation and chromatin binding

We next asked whether and how disrupting IDR interactions of P3F affects transcription of its endogenous target genes. We leveraged the P3F-Halo knock-in Rh30 cells to selectively degrade endogenous P3F-Halo using HaloPROTAC3, a proteolysis-targeting chimera (PROTAC) specific for HaloTag-fused proteins^52^. We found that HaloPROTAC3 induced degradation of endogenous P3F-Halo in 30 min, and 6-hour treatment achieved maximum degradation (**Supplementary figure S4A**). This perturbation creates a cellular environment to express and test P3F variants without the interference of endogenous P3F. Using lentiviral transduction, we stably expressed in the knock-in Rh30 cells wild-type P3F or mutants containing different N-terminal truncations of the IDR (**Figure 2A**) under a doxycycline (Dox)-inducible promoter (**Figure 4A**). We verified the Dox-inducible expression of the P3F variants and found that their expression levels varied at a given Dox concentration (**Supplementary figure S4B**), possibly due to differences in protein size^53–55^. We therefore titrated the Dox concentration for each variant to achieve expression levels comparable to endogenous P3F in Rh30 cells, enabling a fair comparison of their transactivation activities at native expression levels (**Supplementary figure S4C**). We focused on a well-characterized target gene of P3F, *CNR1*^43^, and performed quantitative real-time PCR (qPCR) to examine the effects of disrupting P3F IDR-IDR interactions on its transcription. We found that the *CNR1* mRNA level was significantly reduced upon rapid degradation of endogenous P3F-Halo and the reduction was rescued by exogenous expression of wild-type P3F. While truncating AA 290-510 from its IDR did not significantly affect the ability of P3F to rescue the *CNR1* mRNA level, further truncating its IDR abolished this rescue despite the comparable expression levels of all P3F variants (**Figure 4B and Supplementary figure S4C**). Because the N-terminal truncations of the P3F IDR decrease its homotypic interaction affinity (**Figure 2**), these results indicate that IDR-IDR interactions contribute to P3F-mediated activation of endogenous target genes.

**Figure 4.**
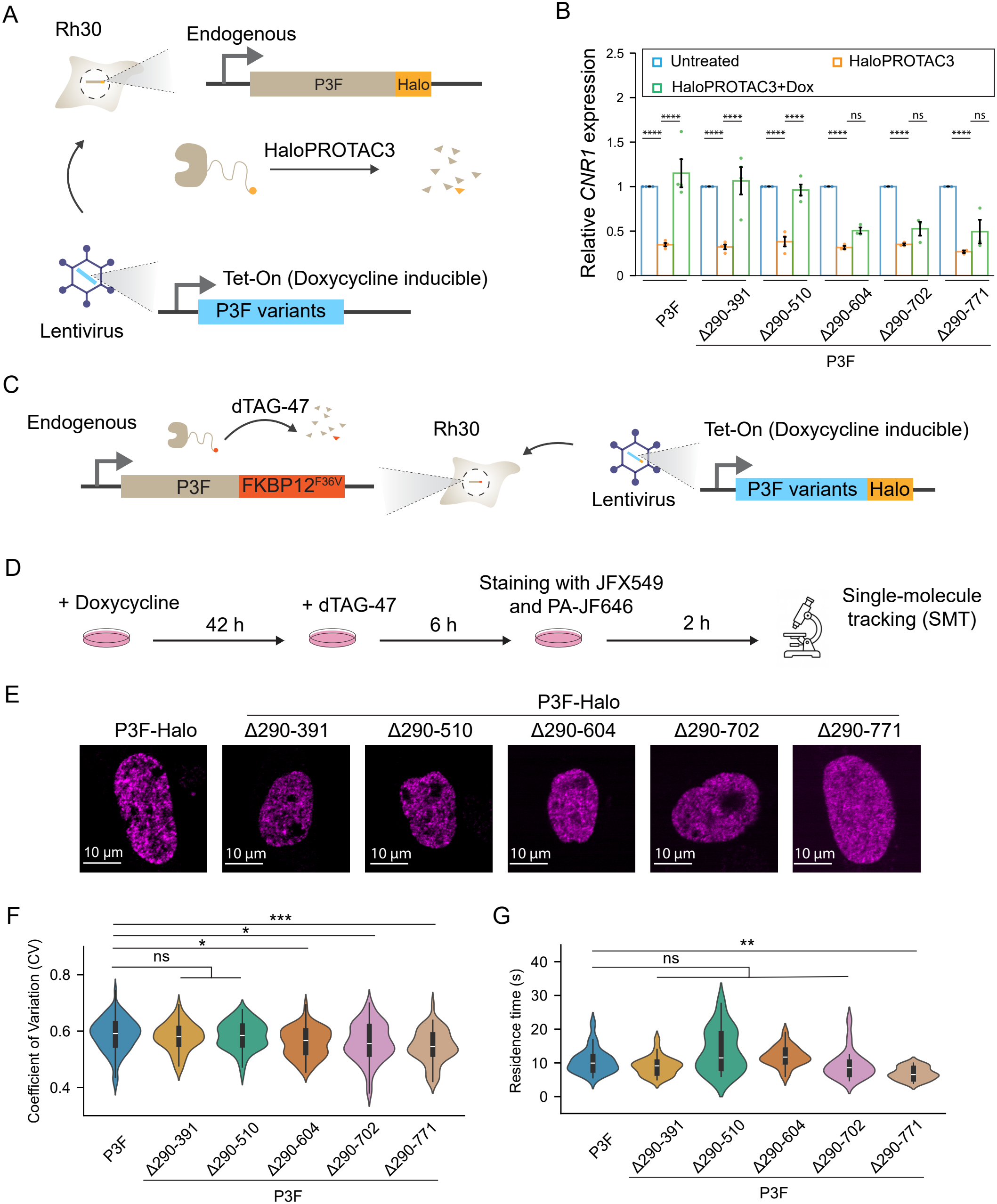
IDR interactions of P3F are important for endogenous gene activation and chromatin binding. (A) Schematic of the strategy used to express exogenous P3F variants and deplete endogenous P3F in Rh30 cells. P3F variants under the control of a doxycycline (Dox)-inducible Tet-On promoter were packaged into lentivirus and transduced into P3F-Halo knock-in Rh30 cells. HaloPROTAC3 was used to selectively degrade endogenous P3F-Halo. (B) qPCR measurement of *CNR1* transcription in P3F-Halo knock-in Rh30 cells under three conditions: untreated; treatment with 500 nM HaloPROTAC3 for 6 hours to degrade endogenous P3F-Halo (HaloPROTAC3); and treatment with 500 nM HaloPROTAC3 for 6 hours together with Dox at the indicated concentration (**Supplementary figure S4C**) for 48 hours (HaloPROTAC3+Dox) to degrade endogenous P3F-Halo and induce expression of an exogenous P3F variant. Data from 4 biological replicates are presented as mean ± S.E.M. Statistical significance was assessed by two-way ANOVA followed by Dunnett’s multiple-comparisons test. ****, p < 0.0001; ns, not significant. (C) Schematic of the strategy used to express Halo-tagged P3F variants and deplete endogenous P3F in Rh30 cells. Halo-tagged P3F variants under the control of a Dox-inducible Tet-On promoter were packaged into lentivirus and transduced into P3F-FKBP12^F36V^ knock-in cells. dTAG-47 was used to selectively degrade endogenous P3F-FKBP12^F36V^. (D) Schematic of the sample-preparation workflow for single-molecule tracking (SMT) of Halo-tagged P3F variants in P3F-FKBP12^F36V^ knock-in Rh30 cells. Cells were treated with Dox to induce expression of a Halo-tagged P3F variant, followed by dTAG-47 to degrade endogenous P3F-FKBP12^F36V^, and then labeled with 100 nM JFX549 and 20 nM PA-JF646 before imaging. (E) Representative confocal fluorescence images of Halo-tagged P3F variants in P3F-FKBP12^F36V^ knock-in Rh30 cells. The cells were treated with Dox at the indicated concentration for 48 hours to induce expression of a P3F variant to a level comparable to endogenous P3F (**Supplementary figure S4F**), followed by treatment with 500 nM dTAG-47 for 6 hours, and labeling with 200 nM JFX646 before imaging. (F) Quantification of the puncta formation propensity of Halo-tagged P3F variants in the cells shown in (E) using the coefficient of variation (CV) of intranuclear fluorescence intensity. Numbers of cells analyzed for each condition, from left to right: N = 78, 63, 67, 66, 61, and 57. Data were acquired from 3 independent imaging sessions. *, p < 0.05; ***, p < 0.001; ns, not significant. (G) Chromatin-binding residence times of Halo-tagged P3F variants determined by SMT, with samples prepared as shown in (D). Numbers of cells analyzed for each condition, from left to right: N = 22, 23, 15, 20, 19, and 16. Data were acquired from 2 or 3 independent imaging sessions. For (F) and (G), violin plots indicate the median, interquartile range, and upper and lower adjacent values; statistical significance was assessed by one-way ANOVA followed by Dunnett’s multiple-comparisons test. **, p < 0.01; ns, not significant.

We also examined how truncating the IDR of P3F affects its hub formation ability at endogenous expression levels in aRMS cells. To this end, we established another knock-in Rh30 cell line, in which the degron tag FKBP12^F36V^ ^56^ was fused to the C-terminus of endogenous P3F, enabling degradation of P3F upon treatment of dTAG-47, a PROTAC specific to FKBP12^F36V^ ^57^. Using western blotting, we confirmed that endogenous P3F-FKBP12^F36V^ in the clonal knock-in cell line is expressed at a level comparable to that of endogenous P3F in wild-type Rh30 cells (**Supplementary figure S4D**). We also found that 6-hour treatment of dTAG-47 was sufficient to degrade endogenous P3F-FKBP12^F36V^ (**Supplementary figure S4E**). Using lentiviral transduction, we stably expressed HaloTag-labeled P3F variants with different IDR truncations under a Dox-inducible promoter in the FKBP12^F36V^ knock-in cells (**Figure 4C**). We used appropriate Dox concentrations to induce expression of HaloTag-labeled P3F variants (**Figure 4D**) at levels comparable to endogenous P3F (**Supplementary figure S4F**), imaged the proteins using confocal fluorescence microscopy (**Figure 4E**), and quantified their hub formation propensities by calculating the CV values of fluorescence intensity across the nucleus. We found that truncating AA 290-510 from the P3F IDR did not significantly affect P3F hub formation, whereas further truncating the IDR significantly impaired hub formation (**Figure 4F**). Our finding that IDR truncations similarly affect IDR-mediated hub formation and endogenous gene activation by P3F further supports an important role for IDR-IDR interactions in P3F-mediated transcriptional activation in Rh30 cells.

We further examined how truncating the IDR of P3F affects its chromatin-binding dynamics by performing SMT of HaloTag-labeled P3F variants in the above-described cell lines. We measured the binding residence times for each P3F variant expressed at levels comparable to endogenous P3F (**Supplementary figure S4G**) and found that most variants exhibited residence times comparable to wild-type P3F. The only exception was the shortest variant, P3F (Δ290-771), which exhibited significantly shorter binding residence times (**Figure 4G**). The finding that IDR truncations affect P3F hub formation and chromatin-binding residence times in non-identical ways suggests that besides homotypic IDR-IDR interactions, other factors may also influence P3F-chromatin binding dynamics.

### P3F IDR exhibits a unique multivalent interactome associated with specific protein sequence features

To further understand the functional roles of P3F hubs, we mapped the IDR-mediated multivalent interactome of P3F using our recently developed method PhaseID. PhaseID combines chemically inducible phase separation and proximity-labeling mass spectrometry to define the protein composition of phase-separated condensates of a given IDR, and therefore its multivalent interactome, in live mammalian cells^23^. PhaseID requires stable expression of two engineered proteins, “core” and “bait”, in a cell type of interest. The core consists of the 24-mer-forming protein FTH1^58^, the biotin ligase TurboID^59^, EGFP, and FKBP, and the bait consists of FRB, mCherry, and the IDR of interest. In the absence of rapalog, TurboID in the core biotinylates proteins with a largely uniform distribution in cells. Upon addition of rapalog, FKBP and FRB heterodimerize^60^, associating the core and bait and thereby the IDR and multimeric FTH1. This markedly increases the IDR’s interaction valency and promotes its phase separation. Under this condition, TurboID preferentially biotinylates proteins enriched within the induced condensates through selective interactions with the IDR. Biotinylated proteins are then isolated and identified by quantitative mass spectrometry^59^. By comparing proximity-labeling mass spectrometry data obtained with and without rapalog induction, proteins showing significant increases or decreases in abundance upon induction are classified as condensate-enriched or condensate-depleted, respectively (**Figure 5A**).

**Figure 5.**
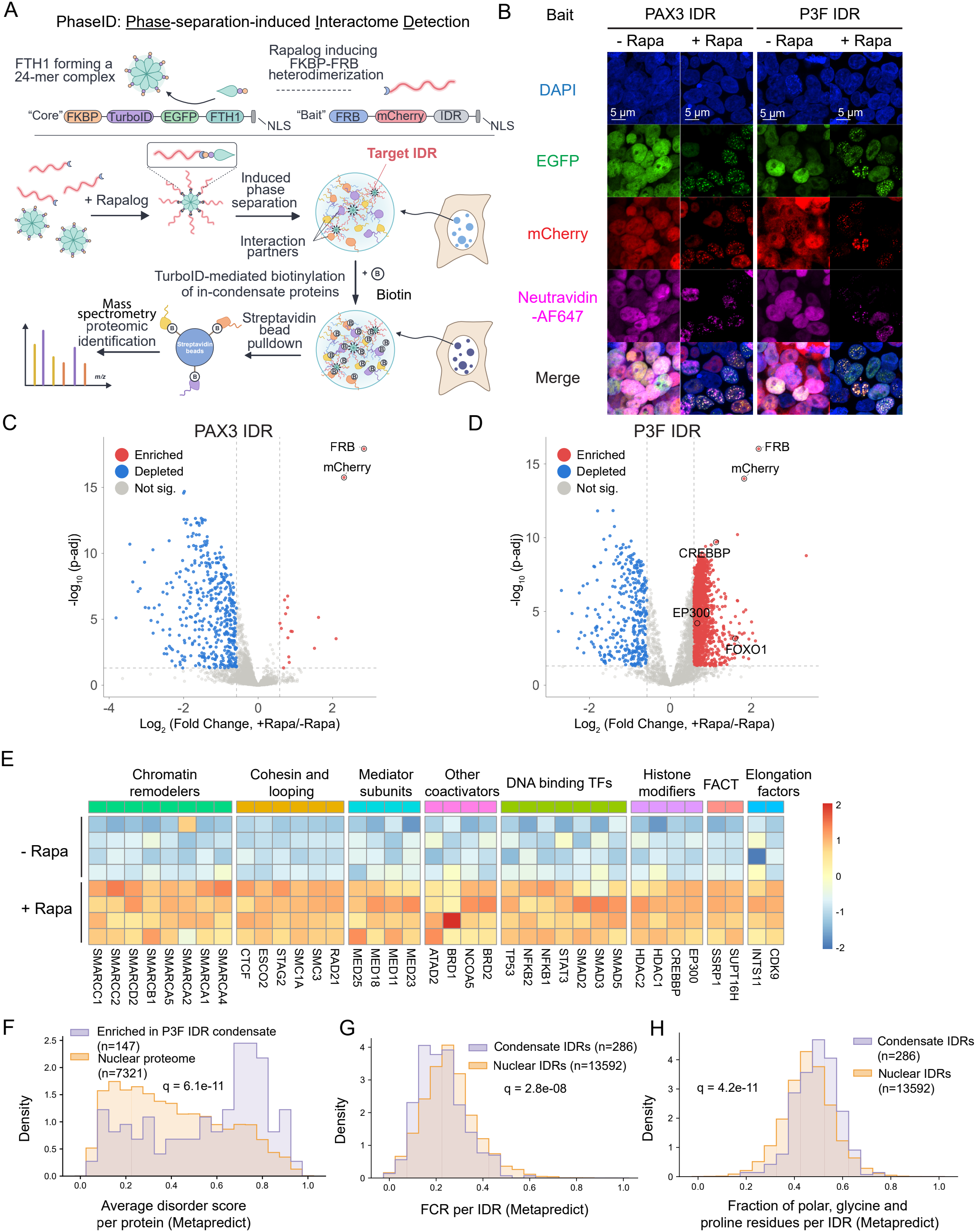
PhaseID reveals that the P3F IDR has a distinct multivalent interactome associated with specific protein sequence features. (A) Schematic of PhaseID design for mapping the multivalent interactome of a nuclear IDR within its condensates. Rapalog treatment induces IDR condensate formation in the nucleus. Proximity-labeling mass spectrometry data obtained with and without rapalog treatment were compared to identify proteins enriched in and depleted from the condensates. (B) Representative fluorescence images from PhaseID experiments showing induction of PAX3 IDR and P3F IDR condensates in HEK293T cells following 2 hours of treatment with 500 nM rapalog (Rapa). DAPI staining was used to visualize nuclei. The EGFP and mCherry channels show the PhaseID core and bait constructs, respectively. Staining with AF647-conjugated neutravidin confirmed that biotinylation occurred predominantly within the induced condensates. (C-D) Volcano plots showing proteins enriched in or depleted from PAX3 IDR (C) and P3F IDR (D) condensates identified by PhaseID. Fold changes were calculated by comparing the abundance of biotinylated proteins with and without rapalog treatment (+Rapa/-Rapa). *P* values were calculated using limma moderated t-test and adjusted using the Benjamini-Hochberg method. Adjusted *p* < 0.05 and |log_2_ fold change| > 0.58 were used as significance thresholds. Proteins significantly enriched in or depleted from condensates are shown in red and blue, respectively, whereas proteins without significant changes (Not sig.) are shown in gray. Bait components and selected known interacting partners are highlighted among the enriched proteins. (E) Heatmap showing transcriptional regulators enriched in P3F IDR condensates following rapalog (Rapa) treatment in PhaseID. The color scale represents protein abundance z-scores, calculated for each protein by subtracting its mean abundance across all samples from its abundance in each sample and dividing by the standard deviation across all samples. Each row represents an individual mass spectrometry replicate. (F) Distributions of the average predicted protein disorder scores for proteins enriched in P3F IDR condensates (purple) and proteins in the nuclear proteome (orange). Condensate-enriched proteins exhibit significantly higher predicted disorder than proteins in the nuclear proteome. (G-H) Distributions of the fraction of charged residues (FCR) in IDRs (G) and the combined fraction of polar residues (S, T, H, N, C and Q), glycine (G), and proline (P) in IDRs (H) for proteins enriched in P3F IDR condensates (purple) versus proteins in the nuclear proteome (orange). For (F-H), protein disorder (F) and IDRs (G-H) were predicted using Metapredict. Each histogram was normalized such that its total area equals 1, with density calculated as the fraction of proteins within each bin divided by the bin width. Statistical significance was assessed using Welch’s t-test, and *q* values were calculated using the Benjamini-Hochberg method. Condensate-enriched IDRs have a significantly lower FCR and a significantly higher combined fraction of polar, glycine, and proline residues than IDRs in the nuclear proteome.

We performed PhaseID for the PAX3 and P3F IDRs in HEK293T cells. We added nuclear localization signal peptides to both the core and bait to ensure that condensates formed in the cell nucleus. In each PhaseID experiment, the core and bait were homogeneously distributed throughout the nucleoplasm before induction and co-condensed into numerous prominent nuclear puncta after treatment with 500 nM rapalog. Whereas the P3F IDR was induced to form condensates in 50% of cells within 15 minutes of rapalog treatment, the PAX3 IDR was induced to form condensates significantly more slowly, appearing in 50% of cells after approximately 45 minutes (**Supplementary figures S5A-B**). This kinetic difference is consistent with our observation that the P3F IDR shows significantly stronger homotypic multivalent interactions than the PAX3 IDR based on the LacO array assay (**Figures 1F-G**). We confirmed that TurboID-mediated biotinylation specifically occurred within the induced condensates by staining the cells with AF647-labeled neutravidin, which binds biotin^59^ (**Figure 5B**). Interestingly, PhaseID identified many more proteins enriched in P3F IDR condensates than in PAX3 IDR condensates, despite similarly prominent condensate formation by the PAX3 IDR upon rapalog induction (**Figures 5C-D**). Both PhaseID experiments successfully identified expected proteins, including the bait components mCherry and FRB, among the top hits with strong in-condensate enrichment (**Figures 5C-D**). Proteins enriched in P3F IDR condensates included histone acetyltransferases known to regulate transcription of P3F target genes, e.g., p300 and its homolog CREB-binding protein (CREBBP). Although p300 had previously been shown to interact with P3F^32^, we found here that both p300 and CREBBP interact with P3F through its IDR (**Figure 5D**). We also found that P3F IDR condensates are enriched in many other proteins with important roles in transcriptional regulation, including chromatin remodelers^61^, histone modifiers^62^, cohesin and loop-mediating proteins^63,64^, DNA-binding TFs^65^, elongation factors^47,66^, the FACT complex^67^, Mediator subunits^68^, and other coactivators^69,70^ (**Figure 5E**). The same proteins were not enriched in PAX3 IDR condensates (**Supplementary figure S5C**). This result suggests that P3F fusion confers unique heterotypic interactions that PAX3 lacks, enabling additional P3F functions.

To identify and exclude nonspecific partners recruited by core or bait domains other than the target IDR, we performed a control PhaseID experiment in HEK293T cells using a bait lacking an IDR. As expected, upon rapalog treatment, biotinylated proteins remained nearly homogeneously distributed throughout the nucleoplasm rather than becoming enriched in detectable puncta (**Supplementary figure S5D-E**). We compared the rapalog-dependent protein fold changes measured by PAX3 IDR and P3F IDR PhaseID with those measured by the “no IDR” control PhaseID and performed cell imaging experiments to validate selected proteins whose fold changes were greater in P3F IDR PhaseID than in the “no IDR” control. We evaluated two in-condensate proteins that had not previously been shown to interact with P3F: ARID1A, a BAF complex component^71^, and HIPK1, a serine/threonine kinase^72^. Specifically, we co-expressed EYFP-labeled P3F and mCherry or mRuby3-labeled POI in U2OS cells and assessed their colocalization using confocal fluorescence microscopy. We detected enrichment of ARID1A and HIPK1 at many individual P3F hubs (**Supplementary figure S5F**). We further confirmed this enrichment by averaging two-color images centered on hundreds of P3F hubs (**Supplementary figure S5G**). These results suggest that P3F interacts with ARID1A and HIPK1, thereby supporting the validity of the PhaseID-defined interactome.

To further characterize the PhaseID-identified interaction partners of PAX3 IDR and P3F IDR in their respective condensates, we focused on proteins whose fold changes were at least 2.8 greater in either IDR PhaseID experiment than in the “no IDR” control (**Supplementary figure S6A**). This stringent criterion allowed us to focus subsequent analyses on proteins showing strong IDR-dependent enrichment in condensates. We found that 147 proteins were enriched in P3F IDR condensates, whereas only 48 proteins were enriched in PAX3 IDR condensates, with 34 proteins shared between the two groups (**Supplementary figure S6B**). Gene ontology analysis showed that the shared proteins are primarily transcriptional regulators and are associated with muscle cell differentiation and tissue development (**Supplementary figure S6C**). In contrast, proteins that uniquely interact with the P3F IDR are also enriched for acetyltransferases and are associated with cell proliferation and protein acetylation (**Supplementary figure S6D**), suggesting additional biological functions specific to the P3F IDR interactome.

An increasing number of reports have documented that proteins’ selective partitioning into biomolecular condensates is dependent on their amino acid sequence features^73–76^. We asked if any sequence feature underlies selective interactions within P3F IDR condensates. We first used Metapredict to analyze each condensate-enriched protein^77^ (see method section) and found that these proteins had significantly higher average predicted disorder than proteins in the nuclear proteome **(Figure 5F)**. We then focused on the IDRs of the condensate-enriched proteins and computed protein sequence features of each IDR using localCIDER^78^. We found that these IDRs had a lower fraction of charged residues (FCR) and a higher combined fraction of polar residues (S, T, H, N, C, and Q), glycine (G), and proline (P) than IDRs in the nuclear proteome **(Figure 5G-H)**. These trends were consistent across multiple IDR prediction methods (**Supplementary figures S6E-I**). Our finding that IDRs enriched in P3F IDR condensates are depleted in charged residues is surprising given previous studies showing that charged residues in IDRs can play important roles in driving condensate formation in other contexts^73,76^. However, our results are consistent with recent work showing that TF IDRs are similarly depleted of charged residues^79^ and that charged residues within IDRs can promote condensate immiscibility and impair Pol II-mediated transcription^80^. Our PhaseID results, together with sequence feature analyses, suggest that IDR-mediated P3F hub formation may enable the selective recruitment of regulatory proteins and thereby facilitate P3F-mediated transcriptional control.

### Enhanced P3F hub formation differentially regulates myogenic and oncogenic transcriptional programs

We further investigated how P3F hubs affect transcriptional regulation by measuring changes in the Rh30 transcriptome upon enhanced P3F hub formation. We modified P3F IDR PhaseID constructs by removing TurboID from the core and used the resulting constructs to promote P3F hub formation at endogenous P3F target genes. Specifically, we stably expressed the modified core together with the P3F IDR-containing bait in the P3F-Halo knock-in Rh30 cells, with bait expression controlled by a Dox-inducible promoter. Given the homotypic interactions of the P3F IDR, we hypothesized that rapalog would induce P3F IDR condensation at endogenous P3F hubs, thereby enhancing P3F hub formation in its native cellular context. We termed this approach <u>Phas</u>e-separation-induced <u>E</u>ndogenous hub <u>Amp</u>lification (PhasEAmp) (**Figure 6A**). To test this hypothesis, we first performed time-lapse imaging of the cells following rapalog treatment. Similar to our PhaseID experiment, we observed numerous P3F IDR condensates forming throughout the nucleus within 1 hour of rapalog treatment (**Figure 6B**). These condensates were significantly more prominent and discrete than endogenous P3F hubs and importantly, colocalized with endogenous P3F hubs (**Figure 6C-D**). These results confirmed that PhasEAmp induces P3F IDR condensation at endogenous P3F hubs, thereby increasing the local concentration of the IDR and enhancing both its homotypic and heterotypic interactions.

**Figure 6.**
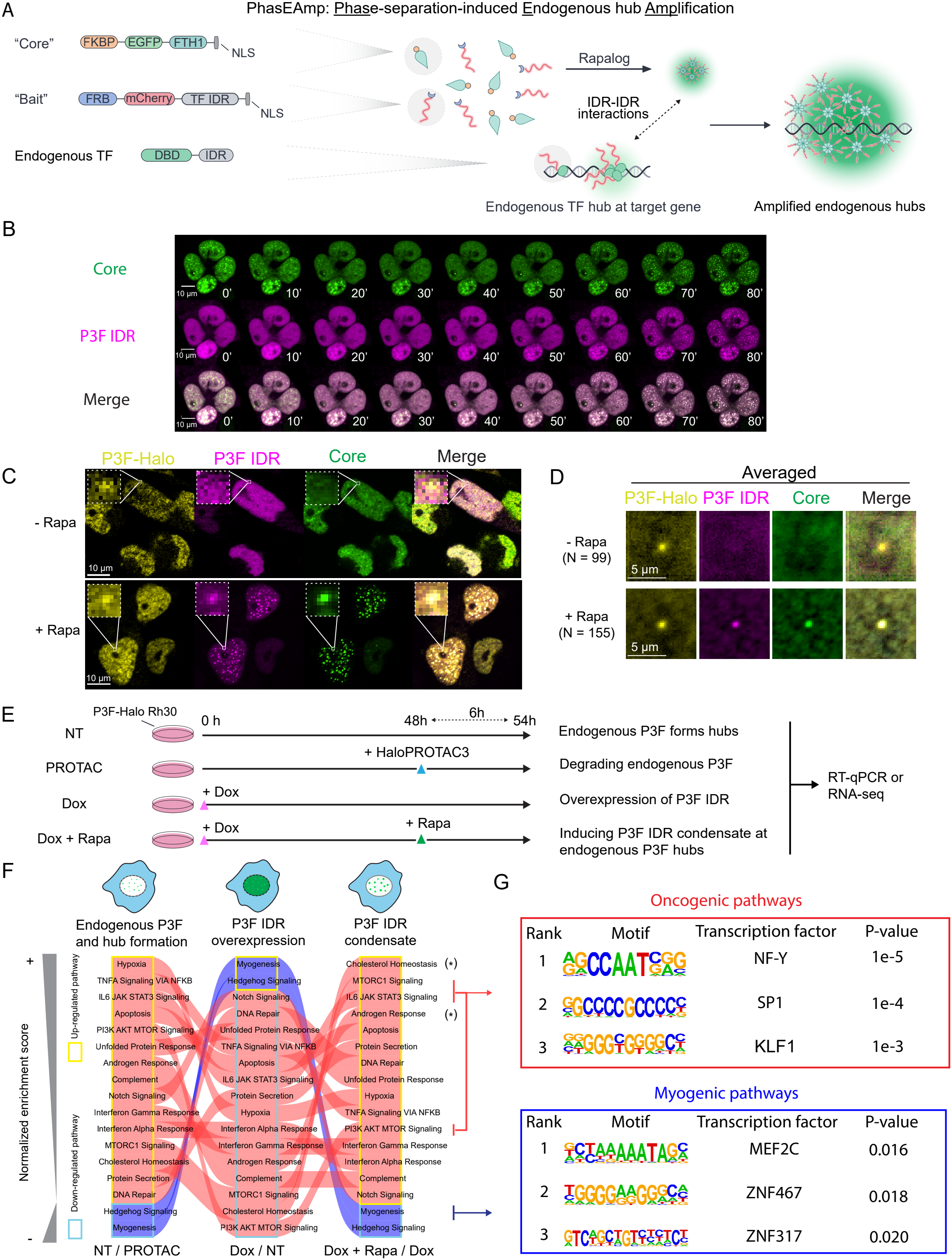
Enhanced P3F hub formation differentially regulates myogenic and oncogenic transcriptional programs. (A) Schematic of PhasEAmp. The core construct is derived from the PhaseID core by removal of the TurboID component, and the bait contains the IDR of the hub-forming transcription factor (TF) of interest. The core and bait are expressed in cells containing the endogenous TF, which forms hubs at its target genes. Upon rapalog treatment, homotypic IDR-IDR interactions direct induced IDR condensates to endogenous TF hubs, thereby amplifying hub formation. (B) Representative time-course fluorescence images from a PhasEAmp experiment showing induction of P3F condensates in P3F-Halo knock-in Rh30 cells following 500 nM rapalog treatment at time zero (0’). The PhasEAmp core and P3F IDR-containing bait are shown in green and magenta, respectively. (C) Live cell fluorescence images showing rapalog (Rapa)-induced P3F IDR condensation at endogenous P3F hubs in PhasEAmp. P3F-Halo knock-in Rh30 cells expressing the PhasEAmp constructs were labeled with 200 nM JFX646 and imaged before and 2h after 500 nM rapalog treatment. The PhasEAmp core, P3F IDR-containing bait, and endogenous P3F-Halo are shown in green, magenta, and yellow, respectively. Zoomed-in views show the region surrounding a single endogenous P3F hub, with a P3F IDR condensate colocalizing with the hub following rapalog treatment. (D) Averaged three-color images centered at individual endogenous P3F hubs from cells imaged as in (C). PhasEAmp core and bait showed enrichment at the endogenous P3F hubs after rapalog (Rapa) addition. n indicates the number of endogenous P3F hubs analyzed. (E) Schematic of the sample-preparation workflow for RT-qPCR and RNA-seq. Four conditions were examined in P3F-Halo knock-in Rh30 cells expressing the PhasEAmp constructs: NT, no treatment, serving as control; PROTAC, HaloPROTAC3 treatment to degrade endogenous P3F-Halo; Dox, doxycycline treatment to induce P3F IDR overexpression; and Dox + Rapa, doxycycline and rapalog treatment to induce P3F IDR condensate formation at endogenous P3F hubs. (F) Sankey plot summarizing GSEA results from RNA-seq experiments and highlighting selected pathways regulated by P3F hub formation in Rh30 cells. Each column represents pathways upregulated or downregulated in the corresponding pairwise RNA-seq comparison indicated at the bottom, reflecting the transcriptional impact of a specific P3F cellular state illustrated by the cartoon at the top. Within each column, pathways are ranked by their normalized enrichment scores from GSEA. Upregulated and downregulated pathways are shown in yellow and cyan boxes, respectively. Individual pathways are connected across P3F states by ribbons, with red and blue ribbons indicating pathways upregulated and downregulated by P3F hub formation, respectively. (G) HOMER motif analysis identified the most enriched motifs in the promoter regions of differentially expressed genes in oncogenic and myogenic pathways in (F). P-values were calculated by a binomial test in HOMER software.

We examined transcription levels in P3F-Halo knock-in Rh30 cells expressing the PhasEAmp constructs under four conditions: NT, no treatment, serving as a control; PROTAC, HaloPROTAC3 treatment to degrade endogenous P3F-Halo; Dox, Dox treatment to induce P3F IDR overexpression; and Dox + Rapa, Dox and rapalog treatment to induce P3F IDR condensate formation (**Figure 6E**). We performed pairwise comparisons to identify transcriptional changes associated with endogenous P3F degradation (PROTAC vs. NT), P3F IDR overexpression (Dox vs. NT), and enhanced P3F hub formation (Dox + Rapa vs. Dox), respectively. We first used qPCR to measure transcription of specific P3F-regulated genes at which we had demonstrated endogenous P3F hub formation (**Figure 3F-G**). We found that upon endogenous P3F degradation, *CNR1* and *CXCR4* were downregulated, *MYCN* and *IGF1R* were upregulated, whereas *ALK* and *MET* transcription remained largely unchanged. This suggests that P3F can either promote or inhibit transcription of its target genes, depending on the gene (**Supplementary figure S7A**). We then focused on genes sensitive to rapid P3F degradation and found that their transcription was also differentially affected by P3F IDR overexpression: *MYCN* and *IGF1R* were upregulated, *CNR1* was downregulated, and *CXCR4* transcription remained largely unaffected. Interestingly, further induction of P3F IDR condensate formation under the overexpression condition suppressed *MYCN* and *IGF1R* expression while promoting *CNR1* expression, producing effects opposite to those of P3F IDR overexpression alone. Together, these results suggest that increasing P3F IDR concentration and promoting its condensation do not exert monotonic effects on target gene transcription; moreover, P3F hub induction can either promote or inhibit transcription in a gene-dependent manner.

We next performed RNA sequencing (RNA-seq) under the four conditions described above (**Figure 6E**) to characterize broader changes in the Rh30 transcriptome upon enhanced P3F hub formation. Cells were treated with HaloPROTAC3 or rapalog for 6 hours before RNA collection for RNA-seq. This treatment duration was sufficient to induce substantial transcriptional changes resulting from P3F degradation or condensate promotion while minimizing secondary effects. We found that upon endogenous P3F degradation, 540 genes were downregulated, whereas 284 genes were upregulated (**Supplementary figure S7B**). Gene set enrichment analysis (GSEA)^81^ revealed significant enrichment of the myogenesis gene set among genes upregulated upon P3F degradation (**Supplementary figure S7C**), suggesting that P3F represses transcription of myogenesis-related genes. This finding is consistent with the established role of P3F in inhibiting myogenic differentiation^8,82^. P3F IDR overexpression upregulated 213 genes and downregulated 161 genes (**Supplementary figure S7D**). Interestingly, GSEA revealed significant enrichment of the myogenesis gene set among the upregulated genes (**Supplementary figure S7E**). In contrast, upon induction of P3F IDR condensation, although fewer genes were affected overall (112 upregulated and 85 downregulated; **Supplementary figure S7F**), the myogenesis gene set was significantly enriched among the downregulated genes (**Supplementary figure S7G**), revealing a functional output opposite to that of P3F IDR overexpression. Importantly, this effect was not simply caused by rapalog treatment: in cells without P3F IDR overexpression, rapalog altered transcription of only 33 genes (4 downregulated and 29 upregulated), and the myogenesis gene set was not significantly affected (**Supplementary figure S7H-I**).

Because the RNA-seq conditions span a range of P3F hub states, comparing pathway responses across these conditions should help distinguish pathways that are specifically affected by P3F hub formation or its enhancement. We therefore summarized the GSEA pathway enrichment results as a Sankey plot (**Figure 6F**). The myogenesis pathway was suppressed in the presence of endogenous P3F that forms small hubs, restored upon P3F IDR overexpression, and suppressed again upon induction of P3F IDR condensates at endogenous P3F hub loci. This pattern suggests that repression of the myogenesis pathway in aRMS cells is specifically associated with P3F hub formation. We then used this pattern as a guide to systematically identify and categorize pathways according to their responses to different P3F states. The Hedgehog pathway followed the same pattern as myogenesis, whereas several oncogenesis-related pathways, including mTORC1 signaling, IL6-JAK-STAT3 signaling, and hypoxia signaling, showed the opposite pattern and were upregulated upon enhanced P3F hub formation. Together, these results suggest that P3F’s oncogenic transcriptional functions are closely associated with its ability to form hubs. We further performed motif enrichment analysis for myogenesis and oncogenesis pathways to determine whether these differentially expressed genes (DEGs) share common upstream regulators. Using HOMER^83^, we analyzed the promoter regions of the DEGs affected by P3F IDR condensate induction (**Figure 6G**). Among genes in the myogenesis pathway that were downregulated upon condensate induction, the most significantly enriched motif was the binding motif of MEF2C, a key myogenic TF^84^. Consistent with this finding, our RNA-seq data showed that P3F condensate induction reduced *MEF2C* expression (**Supplementary figure S7J**), suggesting that MEF2C may contribute to P3F-mediated suppression of myogenic differentiation in aRMS. We next analyzed oncogenic pathways that were upregulated upon P3F IDR condensate induction but unaffected by rapalog treatment alone (**Supplementary figure S7I**), including mTORC1 signaling^85^, PI3K/Akt/mTOR signaling^86^, and IL6-JAK-STAT3 signaling^87^. HOMER analysis of DEGs in these pathways revealed that the most significantly enriched motif was the CCAAT motif recognized by NF-Y (**Figure 6G**), suggesting that NF-Y may contribute to P3F-mediated oncogenic transcriptional programs in aRMS.

Together, our RNA-seq and motif analyses provide mechanistic insights into the pathological transcriptional programs associated with P3F in aRMS and support a model in which P3F hub formation differentially engages transcriptional regulators at distinct target genes, thereby suppressing myogenic differentiation programs while activating oncogenic pathways to promote aRMS tumorigenesis (**Figure 7**).

**Figure 7.**
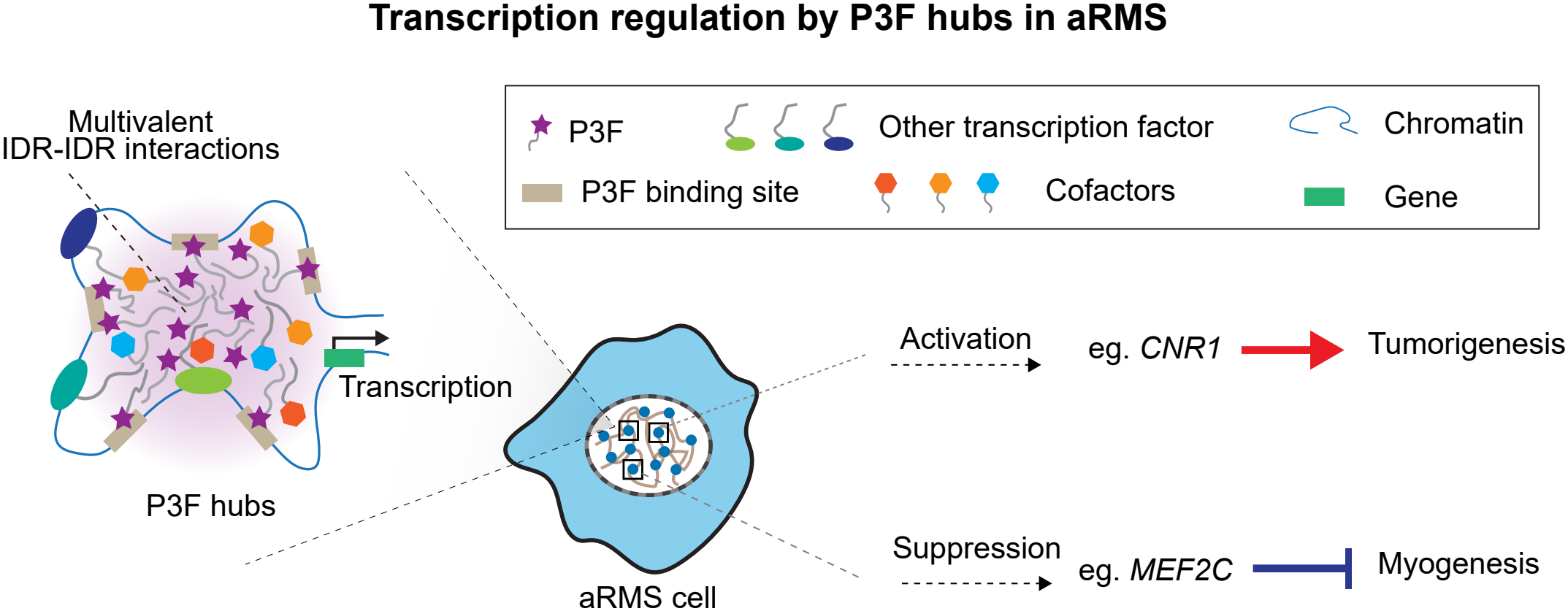
Model schematic of transcriptional regulation by P3F hub formation. P3F forms transcriptional hubs through IDR-mediated interactions in aRMS cells, simultaneously suppressing myogenic gene transcription and activating oncogenic gene transcription. P3F hubs selectively recruit regulatory proteins, including transcription factors and cofactors, to modulate these transcriptional programs.

## Discussion

Gene fusions are important oncogenic drivers, estimated to contribute to the development of ∼17% of human cancers^88,89^. Oncogenic fusion TFs can disrupt normal developmental programs and cell-fate decisions by dysregulating gene expression networks^90,91^. P3F is a hallmark oncogenic fusion TF in aRMS and an attractive therapeutic target^92^. However, an incomplete understanding of the molecular mechanisms underlying its oncogenic function remains a major obstacle to developing effective P3F-targeted therapies. In this study, we characterized P3F interaction behavior and transcriptional function using a combination of quantitative and single-molecule imaging, CRISPR-mediated genome editing, novel chemogenic tools, and functional assays. We showed that endogenous P3F forms local high-concentration hubs at its target genes in aRMS patient-derived Rh30 cells, a neomorphic behavior not exhibited by its parental proteins. The P3F hubs selectively enrich Ser5-phosphorylated RPB1, suggesting that hub formation may promote transcription initiation. Together with similar observations for TFE3 fusion TFs^17^, this finding suggests that recruitment of Pol II to transcriptional hubs may represent a common mechanism by which many oncogenic fusion TFs activate transcription. Another notable finding is that P3F hub formation stabilizes P3F binding to chromatin, consistent with our previous observation that EWS::FLI1 hub formation stabilizes EWS::FLI1-chromatin interactions^13^. These findings suggest that stabilization of TF-chromatin interactions may be a broadly shared function of transcriptional hubs. Furthermore, whereas EWS::FLI1 forms hubs at GGAA microsatellites, P3F forms hubs at genomic loci lacking comparable sequence repeats, suggesting that tandemly repeated TF-binding motifs are not required for transcriptional hub formation.

We showed that P3F hub formation involves homotypic and heterotypic interactions mediated by its IDR. P3F IDR truncation experiments revealed an overall positive correlation between IDR homotypic interactions and P3F hub-formation propensity, as well as its transactivation activity. Notably, certain IDR-truncated P3F variants, specifically Δ290-604 and Δ290-702, exhibited reduced homotypic interactions and hub formation but no significant change in chromatin-binding residence time compared with wild-type P3F (**Figures 2B, 4F-G**). This may reflect a contribution of heterotypic interactions between the P3F IDR and other chromatin-bound proteins to the stabilization of P3F-chromatin interactions. This result also suggests that specific regions within the P3F IDR, such as AA 703-771, may be particularly important in mediating heterotypic interactions with these functionally relevant protein partners. Taken together, our results indicate that the P3F IDR mediates a network of homotypic and heterotypic interactions that underlies P3F function and behavior.

We further employed our novel method, PhaseID^23^, to define the multivalent interactomes of the P3F IDR and PAX3 IDR within their respective condensates in live human cells. PhaseID revealed that the P3F IDR interacts with many more protein partners than the PAX3 IDR, consistent with the neomorphic oncogenic functions of P3F. Beyond identifying known and new cofactors involved in P3F-mediated transcription, PhaseID enabled us to investigate the sequence features of proteins enriched in P3F IDR condensates. We found that condensate-enriched proteins are, on average, more intrinsically disordered than proteins in the nuclear proteome. Interestingly, IDRs of condensate-enriched proteins have a lower fraction of charged residues and a higher combined fraction of polar residues, glycine, and proline than IDRs in the nuclear proteome (**Figure 5G-H**). Although electrostatic interactions have been shown to play important roles in driving condensate formation^75,93,94^, our findings are consistent with a recent study demonstrating that reduced charged residue content can enhance the miscibility of TF condensates with Pol II condensates and promote transcription^80^. Together, these findings suggest that P3F acquires a neomorphic ability to assemble transcriptional hubs that selectively concentrate cofactors with sequence features potentially conducive to interactions with the Pol II transcription machinery, thereby establishing a local molecular environment that promotes oncogenic transcription.

We also modified PhaseID to establish PhasEAmp, a method to induce IDR condensates at endogenous TF hubs in live cells. A key feature that distinguishes PhasEAmp from previously reported approaches for controlling condensate formation^58,95–97^ is its ability to direct induced condensates to endogenous TF hubs by leveraging homotypic IDR–IDR interactions. This feature makes PhasEAmp a valuable tool for studying the functional impact of enhanced hub formation of a given TF in its native cellular and genomic contexts. We anticipate that it will be useful for studying many other TFs besides P3F.

We previously showed that EWS::FLI1 forms IDR-interaction-mediated hubs that are essential for its transcriptional function in Ewing sarcoma cells. Mutations in the EWS IDR that disrupt hub formation reduced transcription of EWS::FLI1-activated genes^13^. Conversely, overexpression of the EWS IDR or TAF15 IDR led to accumulation of either IDR at endogenous EWS::FLI1 hubs and similarly reduced transcription of these genes^98^. Together, these findings support a “Goldilocks principle” for EWS::FLI1-driven transcription, in which an optimal level of IDR-IDR interactions is required to activate endogenous target genes. A similar requirement of an optimal level of interaction or condensate formation has been demonstrated for several other transcriptional regulators^99,100^. Here, although P3F IDR overexpression downregulated *CNR1*, a P3F-activated gene, further induction of P3F IDR condensation at endogenous P3F hubs increased *CNR1* expression (**Supplementary figure S7A**), contrary to the prediction of the simple Goldilocks model. We therefore speculate that P3F IDR overexpression downregulated *CNR1* via a different mechanism.

One possibility is that, unlike the EWS IDR at endogenous EWS::FLI1 hubs, overexpressed P3F IDR does not accumulate sufficiently at endogenous P3F hubs. Instead, a fraction of the exogenous P3F IDR may bind elsewhere in the nucleus and compete for coactivators required for P3F-mediated transcription^101,102^, thereby reducing target gene transcription. Upon condensation induction, however, the P3F IDR became efficiently enriched at endogenous P3F hubs (**Figure 6C-D**), facilitating recruitment of essential coactivators and promoting target gene transcription. This IDR-competitive binding model could also explain the regulation of P3F-repressed genes, including *MYCN*, *IGF1R,* and *MEF2C*, which were upregulated upon rapid P3F degradation (**Supplementary figure S7A, S7J**). For these genes, a fraction of the exogenous P3F IDR may bind elsewhere in the nucleus and compete for corepressors required for P3F-mediated transcriptional repression, thereby drawing these proteins away from endogenous P3F hubs and increasing target gene transcription. Induction of P3F IDR condensation at endogenous hubs may then recruit these corepressors back to the hubs, restoring transcriptional repression.

Although previous studies have shown that P3F can block myogenic differentiation while activating oncogenic transcriptional programs^32,103,104^, how P3F exerts these opposing transcriptional effects remains unclear. Our finding that enhanced P3F hub formation selectively suppressed the myogenesis pathway while promoting multiple oncogenic pathways suggests hub formation may play an important role in the context-dependent regulatory functions of P3F. We hypothesize that P3F may form hubs with distinct molecular compositions depending on the genomic context, thereby promoting transcriptional activation at some genes while mediating repression at others. Future development of methods that enable characterization of hub or condensate composition at specific genomic loci will be important for testing this hypothesis.

Our findings linking pathological suppression of myogenesis and activation of oncogenic transcriptional programs to neomorphic P3F hub formation also suggest that the multivalent IDR-IDR interactions driving P3F hub formation may represent a therapeutic vulnerability in fusion-positive aRMS. An increasing number of IDR-containing oncoproteins have been shown to form aberrant hubs or condensates through multivalent IDR-IDR interactions across diverse cancer types^13,16,17,105,106^. A systematic investigation further revealed that condensate-forming propensity is widespread among fusion oncoproteins^19^. Thus, the approaches developed here to dissect P3F hub formation, composition, and function may provide a broadly applicable framework for studying other fusion oncoproteins and identifying therapeutic vulnerabilities associated with their aberrant interaction behaviors.

### Limitations of the study

Although our results from multiple orthogonal approaches support an important role for IDR-IDR interactions in P3F hub formation, coregulator recruitment, and transcriptional regulation, several limitations of this study remain. First, our loss-of-function studies relied on truncation of different regions of the P3F IDR. Although these truncations disrupted hub formation, they may also have removed sequences required for other P3F functions. Thus, tools that selectively disrupt P3F hub formation without otherwise altering P3F function will be important for more directly establishing the specific contribution of hub formation. Second, although we examined P3F interactions with several important coregulators and comprehensively characterized the multivalent interactome of the P3F IDR in a synthetic condensate system using PhaseID, our proteomic experiments were performed in HEK293T cells. This approach may therefore miss cell type-specific interaction partners present in aRMS cells. Third, our knock-in cells were derived from a single clonal cell line, raising the possibility that clone-specific properties could influence findings from subsequent experiments. Finally, our study did not include animal models, which will be important for evaluating the *in vivo* and potential clinical relevance of our findings.

## Acknowledgements

We thank all the Chong lab members for helpful discussions of the study. We thank Leishu Lin for providing the EGFP-RPB1 (N792D) plasmid. We thank Steven Rosen for the generous gift of human HS-5 cells. We thank Luke D. Lavis, Jonathan B. Grimm, and the Open Chemistry team at Janelia Research Campus for the generous gift of PA-JF and JFX dyes. We thank the Proteome Exploration Laboratory and Flow Cytometry and Cell Sorting Facility at Caltech. This work was funded by a Pew-Stewart Scholar for Cancer Research Award (to S.C.), the Mallinckrodt Research Grant (to S.C.), the Margaret E. Early Medical Research Trust (to S.C.), the Alex’s Lemonade Stand Foundation Innovation Grant under award number 1260879 (to S.C.), Shurl and Kay Curci Foundation (to S.C.), Searle Scholars Program (to S.C.), W. M. Keck Foundation Bridge Funding Initiative (to S.C.), and Merkin Innovation Seed Grant (to S.C.).

## Author contributions

S.C. and Y.Z. conceived the project. Y.Z., S.C. and M.D. designed the experiments. Y.Z. made knock-in cell lines and stable cell lines. Y.Z. performed DNA FISH, single-molecule imaging, immunoblotting, immunofluorescence, RT-qPCR, and RNA sequencing experiments and analyses.

M.D. performed LacO array assay, luciferase assay, soft agar colony formation assay, and polyHEMA proliferation assay. C.J.L. performed sequence feature analyses. Y.Z., J.G., T.-Y. W., and Q.H. performed PhaseID experiments. B.M. performed preliminary investigation. S.Y. set up SMT and PALM platforms and developed analysis code. Y.Z. and M.D. drafted the manuscript. Y.Z., and S.C. revised the manuscript. S.C., M.V.S., and T.-F.C. acquired research funding and supervised the project. All authors approved the manuscript.

## Methods

### Cell culture and transfection

Patient-derived PAX3::FOXO1 (P3F) fusion positive Rh30 cells (CRL-2061, ATCC) were cultured in RPMI 1640 medium (30-2001, ATCC) supplemented with 10% fetal bovine serum (SH30396.03, Cytiva) and 1% penicillin-streptomycin (15140122, Gibco). Human U2OS cells (a gift from Tjian + Darzacq lab at UC Berkeley) were cultured in low glucose DMEM medium (Fisher Scientific, 10-567-022) supplemented with 10% fetal bovine serum and 1% penicillin-streptomycin. Human HEK293T cells (a gift from Tjian + Darzacq lab at UC Berkeley) and human stromal cell line HS-5 (a gift from Steven Rosen lab at City of Hope) were cultured in high glucose DMEM medium (10-566-024, Fisher Scientific) supplemented with 10% fetal bovine serum and 1% penicillin-streptomycin. Cell culture was incubated at 37℃ with 5% CO_2_ and routinely tested for mycoplasma contamination. All transfections were done using Lipofectamine 3000 transfection reagent (L3000015, Invitrogen) according to the manufacturer’s instructions unless specified.

### Reagent and drug treatment

Doxycycline (TCD4116-5G, VWR) was used at concentrations from 1 ng/mL up to 100 ng/mL to induce P3F variant expression depending on the experimental design. 100 ng/mL doxycycline was used to induce PhaseID and PhasEAmp bait construct expression for 24 hours and 48 hours, respectively. HaloPROTAC3 (GA3110, Promega) was used at 500 nM to treat the P3F-Halo knock-in cells for various durations to degrade endogenous P3F-Halo. dTAG-47 (7530, Bio-Techne Corporation) was used at 500 nM to treat the P3F-FKBP12^F36V^ knock-in cells for various durations to degrade endogenous P3F-FKBP12^F36V^. Rapalog (635056, Takara Bio) was used at 500 nM to induce PhaseID and PhasEAmp condensate formation. Biotin (B4501, Sigma-Aldrich) was used at 50 µM for 1 hour before harvesting cells in PhaseID. HaloTag ligands JFX549, JFX646, PA-JF549 and PA-JF646 were generously provided by Luke D. Lavis, Jonathan B. Grimm, and the Open Chemistry team at Janelia Research Campus.

### Constructs and cloning

All plasmids were constructed via Gibson assembly using HiFi DNA Assembly Master Mix (E2621X, NEB). Primers for amplification of assembled fragments were designed in Snapgene (Dotmatics) and synthesized via Integrated DNA Technologies (IDT). Human PAX3, FOXO1, and P3F cDNA templates were purchased from Addgene (plasmid 78335, 153141, and 115526) respectively. For puncta formation assays, full-length sequence fragments were fused with C-terminal HaloTag and inserted into a pcDNA derived mammalian expression vector. For LacO array plasmids, IDRs of PAX3, FOXO1, and P3F were amplified and assembled with either an EYFP-LacI-NLS backbone previously described^13^ to generate EYFP-IDR-LacI-NLS plasmids, or a pcDNA3.1-derived backbone to generate mCherry-IDR-NLS plasmids. Truncated variants of the LacO array plasmids were constructed by designing primers to partially amplify P3F IDR and other regions of the parental plasmids and assembled to generate the IDR-truncated variant plasmids. Truncated variant plasmids for the luciferase assay plasmids were constructed by designing primers to partially amplify P3F IDR and other regions of the parental plasmids and assembled to generate the IDR-truncated variant plasmids in a pcDNA derived backbone. For doxycycline-inducible lentiviral transfer plasmids (pLenti-TetOn), first, wild-type P3F fused with a Flag tag was amplified and assembled with a lentiviral plasmid backbone from Addgene (plasmid 17452) to generate pLenti-TetOn-P3F-Flag. Then, truncated variants of P3F-Flag were generated. Likewise, the HaloTag version of doxycycline-inducible lentiviral plasmids of P3F truncated variants were generated. For LacO array assay assessing the coactivator recruitment, full-length human p300, BRD4, MYCN, MYOG, and MYOD1 sequences were purchased from Addgene (plasmid 23252, 65378, 120462, 120465, and 167716 respectively) and amplified, then assembled with the pmCherry-C1 backbone. EGFP-RPB1 (N792D) was cloned by replacing the HaloTag in Halo-RPB1 (N792D) (a gift from Tjian + Darzacq lab at UC Berkeley) with EGFP. EYFP-P3F was cloned by Gibson assembly of EYFP-containing backbone amplified from EYFP-PAX3 IDR-LacI and full length P3F amplified from Halo-P3F. mCherry-MED1 was previously published^99^. mCherry-ARID1A and mRuby3-HIPK1 were previously generated ^23^. PhaseID core and bait plasmids were generated by first subcloning the original plasmids ^23^ into the lentiviral (pLenti) and the pLenti-TetOn backbone, respectively, and the bait plasmids were generated by replacing EWSR1 IDR with PAX3 IDR or P3F IDR using Gibson assembly. PhasEAmp core plasmid was generated by removing TurboID from the PhaseID core plasmid using Gibson assembly.

### CRISPR/Cas9-mediated knock-in cell line generation

We followed previously well-established CRISPR/Cas9-mediated genome editing procedure^13,34^. Briefly, we first designed sgRNA using the online design tool (https://crispor.gi.ucsc.edu/) and subcloned the top 3 efficient sgRNA sequences (sgRNA#1: tcaagacaacgacacatagc; sgRNA#2: caagacaacgacacatagct; sgRNA#3: acgacacatagctgggtgtc) into a Cas9 plasmid. For HaloTag knock-in cells, we generated a repair plasmid by modifying a pUC57 plasmid to incorporate coding sequences for TEV protease recognition epitope (EDLYFQS), HaloTag and FLAG-tag flanked by ∼800 bp of genomic homology sequence (homology arm) of FOXO1 C-terminus on either side. The TEV linker sequence was between FOXO1 and HaloTag. We also introduced synonymous mutations (last 9 codons of FOXO1 before TGA) in the homology sequence to prevent the Cas9-sgRNA complex from re-cutting the repaired sequences. Then, we co-transfected Rh30 cells with the repair plasmid together with the sgRNA-containing Cas9 plasmid (3:1 mass ratio for repair plasmid to Cas9 plasmid), for each sgRNA respectively. 24 hours after transfection, we pooled cells transfected with each of the sgRNA individually and used flow cytometry to sort for YFP (mVenus on the Cas9 plasmid) positive, successfully transfected cells. To generate the HaloTag knock-in cells, we grew the YFP-positive cells for about two weeks, labeled them with 500 nM HaloTag TMR ligand (G8251, Promega), sorted for HaloTag-positive cells and plated single cell into 96-well plates. Clones were then expanded and screened by genomic PCR (multiple pairs of primers annealing to the genomic sequences and repair plasmid sequence). Successfully edited clones were further verified with immunoblotting and Sanger sequencing. For further studies, we chose a knock-in clone that expresses Halo-tagged P3F at a level similar to the endogenous P3F in wild-type Rh30 cells.

For FKBP12^F36V^ degron knock-in cell, we replaced the TEV-Halo-Flag sequence in the repair plasmid for P3F-Halo knock-in experiment with FKBP12^F36V^-Flag-T2A-EGFP amplified from pAW62.YY1.FKBP.knock-in.mCherry (Addgene, 104370) and EGFP. We also replaced the mVenus with mCherry in the repair plasmid in order to have better separation between mCherry and EGFP than YFP (mVenus) and EGFP. We then used the same sgRNAs to co-transfect wild-type Rh30 cells with the new repair plasmid. Similar cell sorting procedures were carried out, except that instead of using YFP and HaloTag TMR ligand, the first and the second sorting utilized mCherry and EGFP, respectively, expressed by cells with stable integration. Single cell clones were screened by genomic PCR and further validated by immunoblotting and Sanger sequencing.

For further studies, we chose a knock-in clone that expresses FKBP12^F36V^-tagged P3F at a level similar to the endogenous P3F in wild-type Rh30 cells.

### Lentivirus generation and stable cell line construction

Lentivirus was packaged in HEK293T cells. To generate doxycycline-inducible stable cell lines, HEK293T cells in 6-well plate were co-transfected with the pLenti-rtTA (26429, Addgene), psPAX2 (12260, Addgene) and pMD2.g (12259, Addgene) using PolyJet (SignaGen Laboratories, SL100688). After 48 hours, the supernatant was collected, filtered with a 0.45-µm syringe filter (431220, Corning) and added to Rh30 knock-in cells in 6-well plate. Polybrene Transfection Reagent (TR-1003-G, Millipore) was supplemented to improve transduction efficiency. After 24 hours, medium was changed to fresh RPMI-1640 medium and another 24 hours later, medium containing blasticidin (15 µg/mL) was replenished to select transduced cells for at least one week. For expressing P3F IDR-truncated variants and the HaloTag version of the truncated variants, the Rh30 cells stably expressing rtTA were transduced with lentivirus carrying doxycycline-inducible TetOn expressing vectors (pLenti-TetOn) and selected with puromycin (0.5 µg/mL) for at least a week. The double-transduced cells were maintained in selection medium and passed for related experiments.

For PhaseID stable cell line generation, sequential lentiviral transduction was conducted in HEK293T cells to stably express rtTA, PhaseID core and the corresponding bait constructs, and after each transduction, cells were selected by blasticidin (6 µg/mL), hygromycin (200 µg/mL) and puromycin (1 µg/mL), respectively, for at least a week. The transduced cells were maintained in selection medium and passed for related experiments.

For PhasEAmp stable cell line generation, sequential lentiviral transduction was conducted in P3F-Halo knock-in Rh30 cells to stably express rtTA, PhasEAmp core and the bait constructs, and after each transduction, cells were selected by blasticidin (15 µg/mL), hygromycin (150 µg/mL) and puromycin (0.5 µg/mL), respectively, for at least a week. The transduced cells were maintained in selection medium and passed for related experiments.

A control Rh30 cell line stably expressing H2B-Halo was generated by transfecting wild-type Rh30 cells with H2B-Halo plasmid in a PiggyBac vector along with a PiggyBac transposase plasmid. 48 hours after transfection, cells were selected with 1 µg/mL puromycin for about one week and then passed for related experiments.

### Immunoblotting

After Rh30 cells were treated according to the specific experimental design, cells were washed with ice-cold PBS and then lysed in mild lysis buffer containing protease inhibitor cocktail (11836170001, Millipore Sigma), 50 mM Tris (pH = 7.5), 150 mM NaCl, 0.5 % Triton X-100. Total cell lysates were incubated on ice for 30 min and then centrifuged at 15,000g at 4°C for 20 min. Equal amounts of total protein were separated via 4-15% SDS-PAGE gel and transferred to nitrocellulose membranes. The membranes were blocked with TBS containing 0.1% Tween-20 and 5% milk and then incubated with primary antibodies overnight at 4°C. The next day, membranes were washed, incubated with the appropriate horseradish peroxidase-conjugated secondary antibodies, and were developed using horseradish peroxidase-based chemiluminescent substrate (34580, Thermo Scientific). The following primary antibodies were used for immunoblotting: FOXO1 (2880S), Flag-Tag (14793S), and GAPDH (2118S) from Cell Signaling Technology, Vinculin (sc-73614) from Santa Cruz Biotechnology. Horseradish peroxidase-labeled goat anti-rabbit (PI31460) or anti-mouse (PI31430) secondary antibodies were purchased from Pierce

### Immunofluorescence

For immunofluorescence, after cells were treated according to the specific experimental design and reached ∼80% confluency in 12-well plates (25-106MP, Genesee) containing coverslips (12CIR-1.5, Fisher Scientific), cells were washed twice with PBS and fixed with 4% paraformaldehyde (15710-S, Electron Microscopy Sciences) in PBS for 10 min at room temperature. Cells were then washed 3 times with PBS and permeabilized with PBS containing 0.1% Triton X-100 for 10 min at room temperature. Following incubation in blocking buffer (PBS containing 0.1% Triton X-100 and 5% BSA) for 30 min at room temperature, coverslips were incubated overnight at 4°C in primary antibody diluted in blocking buffer. Following three 5-min washes in PBS, coverslips were incubated for 1 hour at room temperature in the dark in secondary antibody at 1:1000 dilution in blocking buffer. Following three 5-min washes with PBS, coverslips were mounted in VECTASHIELD PLUS antifade mounting medium with DAPI (H-2000-2, Vector Laboratories). Coverslips were dried and kept in −20°C before images were taken. Primary antibodies used were anti-RPB1 (ab26721, 1:1000), anti-RPB1 p-Ser2 (ab5408, 1:500) and anti-

RPB1 p-Ser5 (ab193468, 1:100) from Abcam. Alexa Fluor 647 (AF647)-conjugated Neutravidin was home-made following a protocol previously described^59^. Secondary antibodies used were anti-rabbit Alexa Fluor 488 (A-21206) and anti-mouse Alexa Fluor 488 (A-21202) from ThermoFisher Scientific).

### Confocal microscopy

Confocal imaging was performed on a Nikon Eclipse Ti2 AX R point-scanning confocal microscope. Samples were illuminated with a Nikon LUA-S4 laser unit using the following lasers: 405 nm (excitation of DAPI), 488 nm (excitation of EGFP and EYFP), 561 nm (excitation of JFX549, mRuby3 and mCherry), and 640 nm (excitation of JFX646, Red 650 and AF647). For multichannel images, the “minimal crossover” was chosen for filter and imaging setups such that there was no bleed-through between the channels. Z-stacks were acquired with a pinhole size of 1 Airy unit. For live cell imaging, cells were cultured in high-quality MatTek imaging dish (MatTek Corporation, P35G-1.5-14-C) and imaged with a 60x/NA 1.42 oil objective (CFI Plan Apochromat Lambda D 60X Oil, MRD71670, Nikon). A stage incubator was used to maintain humidity and 37°C with 5% CO_2_ in imaging chamber. For fixed cell imaging, imaging setups were the same as live cell imaging except that samples were imaged at room temperature without CO_2_ supplement.

### Quantitative real-time PCR (qPCR)

Doxycycline-induced Rh30 HaloTag knock-in cells were induced with 100 ng/mL doxycycline to induce wild-type and truncated variants of P3F for 48 hours and treated with HaloPROTAC3 for 6 hours before harvesting. Cells were rinsed with PBS and total RNAs were extracted using Trizol (15596026, Invitrogen) following the manufacturer’s instructions, and equal amounts of total RNA from each sample were reverse transcribed to cDNA using PrimeScript RT Master Mix (RR036A, Takara) according to the manufacturer’s instructions. Synthesized cDNA was diluted and used to perform real-time PCR using PowerUp SYBR Green Master Mix (A25776, Applied Biosystems) on a QuantStudio 5 Real-time qPCR system. Ct values from each reaction were collected and the *ΔΔ*Ct method was used to calculate the normalized fold change of relative mRNA expression. The primers used for respective genes:*MYCN* (forward-CACAAGGCCCTCAGTACCTC, reverse-ACCACGTCGATTTCTTCCTC), *ALK* (forward-CGAGCTGTTCAGTTGGTGGA, reverse-AGGAGCTATGACCAGTCCCG), *MET* (forward-ATTTTGCTTTGCCAGTGGTGG, reverse-AGCGATGTTGACATGCCACT), *CXCR4* (forward-CAGCAGGTAGCAAAGTGACG, reverse-GTAGATGGTGGGCAGGAAGA), *CNR1* (forward-CTTCACGGTCCTGGAGAACC, reverse-ACCCCACCCAGTTTGAACAG), *IGF1R* (forward-GAAGTCTGGCTCCGGAGGAGGGTC, reverse ATGTGGAGGTAGCCCTCGATCAC).

### 3D DNA FISH

We followed the published 3D DNA FISH protocol^13^, except that the endogenous P3F-Halo in Rh30 knock-in cells were labeled with the JFX549 HaloTag ligand before fixation. The DNA FISH probes were prepared by incorporating Red 650 dUTP (enhanced Cy5, ENZ-42522, Enzo) into relevant bacterial artificial chromosome (BAC) DNA with the Nick Translation DNA Labeling System (ENZGEN1110050, Enzo) according to the manufacturer’s instructions. The following BAC clones (purchased from BACPAC Resources Center at Children’s Hospital Oakland Research Institute) were used for generating locus-specific FISH probes: RP11-379D8 (for *IGF1R*), RP11-1025K11 (for *MYCN*), RP11-701P18 (for *ALK*), RP11-95I20 (for *MET*), RP11-885D14 (for *CXCR4*), RP11-111F14 (for *CNR1*). Probes for control genes (ADGRA3 and REEP5) were previously published^13^. Ultrapure, genomic DNA-free BACs were extracted with QIAGEN Large-Construct Kit (12462, QIAGEN) before being used as the template DNA in nick translation reactions. Synthesized probes were purified using Amersham MicroSpin G-50 columns (27533001, Cytiva) following the manufacturer’s instructions.

### Photoactivated localization microscopy (PALM)

Rh30 HaloTag knock-in cells were cultured on pre-cleaned high precision coverslip (ES0117650, Azer Scientific Inc.), stained with 200 nM PA-JF549 for 15 min and incubated in fresh medium for 30 min twice. Cells were then fixed using 4% paraformaldehyde (15710-S, Electron Microscopy Sciences) supplemented with 0.2% glutaraldehyde (340855-25ML, Sigma Aldrich) for 15 min, followed by 5 min-rinse in PBS for three times. Coverslips were then transferred to Attofluor^TM^ cell chamber (A7816, Invitrogen). 0.1 µm FluoSpheres yellow-green fluorescent beads (F8803, Invitrogen) were diluted at 1:100,000 in DPBS with calcium and magnesium (14-040-141, Thermo Fisher,) and added to the coverslips for at least 10 min at room temperature before imaging.

The samples were imaged on a Nikon Eclipse Ti2 N-STORM microscope with a 100x/NA 1.49 oil-immersion objective (CFI SR HP Apochromat TIRF 100xAC Oil, MRD01995, Nikon) under highly inclined and laminated optical sheet (HILO) illumination under continuous, simultaneous photoactivation (405 nm) and excitation (561 nm) provided by a Nikon LUN-F solid-state laser unit. Fluorescence from PA-JF549 was filtered through a 593/40 nm single-band bandpass filter (FF01-593/40-25, Semrock) and detected on an iXon Ultra 897 EMCCD (Andor). A 50 ms exposure time was used, and cells were imaged until all single molecules were bleached (around 20,000 frames). Images of the fiducial marker (fluorescent bead) positions were obtained every 100 frames.

NIS-Elements software (Nikon) was used to identify single-molecule localizations in each frame, with the following settings: minimum height: 1500, maximum height: 65535, CCD baseline: 100, minimum width: 200 nm, maximum width: 600 nm, initial fit width: 300 nm, maximum axial ratio: 1.2, maximum displacement: 0. Fiducial markers were identified under identical settings except for minimum height: 3000. Drift correction was performed based on the fiducial marker positions, and the localizations were exported as a .csv file. Homemade python script was used to correct photoblinking, perform Ripley’s analysis and generate the reconstructed PALM images ^15^.

### Single-molecule tracking (SMT)

SMT of P3F-Halo and the IDR-truncated variants were performed on a Nikon Eclipse Ti2 N-STORM microscope with a 100x/NA 1.49 oil-immersion objective (CFI SR HP Apochromat TIRF 100xAC Oil, MRD01995, Nikon) under highly inclined and laminated optical sheet (HILO) illumination and detailed experimental procedure was previously published^13,107^. Briefly, Rh30 HaloTag knock-in cells were cultured on pre-cleaned high precision coverslip (ES0117650, Azer Scientific Inc.), sequentially stained with 20 nM PA-JF646 and 100 nM JFX549, and transferred to AttofluorTM cell chamber (A7816, Invitrogen). Medium was changed to phenol-red-free RPMI supplemented with relevant drug treatment for imaging. PA-JF646 was activated by a 405 nm laser and excited by a 640 nm laser while JFX549 was excited by a 561 nm laser line. The incubation chamber was held humidified at 37°C with 5% CO_2_ and the objective was also heated to 37°C using an objective heating collar. The emitted fluorescence from JFX549 and PA-JF646 were split using a 635 nm long-pass dichroic beamsplitter (Semrock, Di02-R635-25x36) and then recorded by two iXon Ultra 897 EM-CCD cameras (Andor) after passing through proper filters (593/40 nm single-band bandpass filter (FF01-593/40-25, Semrock) for 561 nm channel and 676/37 nm single-band bandpass filter (FF01-676/37-25, Semrock) for PA-JF646 channel). P3F hubs were visualized in the 561 nm channel, while individual molecules detected in the PA-JF646 channel were tracked in real time. A low 405 nm activation power was used to ensure sufficiently sparse activation of PA-JF646 labeled proteins and allow for SMT. We used a long camera exposure time (500 ms per frame) so that fast diffusing molecules were blurred out and only bound molecules were detected. We took 2000 frames for each SMT movie. In the 561 nm channel, time-lapse images (one frame acquired every 10 s with a frame acquisition time of 500 ms) were taken to track the location of hubs during the entire acquisition with minimized levels of photobleaching.

The analysis was performed following previously published work and is briefly described below. SMT data from the PA-JF646 channel was analyzed using SLIMfast^108^, a GUI based on a MATLAB implementation of the MTT algorithm^109^, and is available in the supplemental materials of a previous publication^13^. Single-molecule trajectories were extracted using the following parameters: localization error: 10^−6^ deflation loops: 3; maximum number of competitors: 5; maximal expected diffusion constant (μm^2^/s): 0.1.

For SMT experiment analyzing residence time of in and outside of hubs, binary masks of the hub were generated from the 561 nm channel using a published ImageJ Macros script. Using a published MATLAB code, single-molecule trajectories were then sorted into in-puncta and out-of-puncta trajectories based on the fraction (F) of time a molecule spent in the hubs. We considered a trajectory with F > 50% to be in-hub and only focused on the in-puncta trajectories for downstream analyses. For SMT analyzing residence time of P3F IDR-truncated variants, no mask was used and all trajectories in the nucleus were subjected to analysis to determine the overall residence time of IDR-truncated variants. A survival probability curve was generated from the survived trajectories and fit to the following one-component exponential model: *P*(*t*) = *e*^−*k_obs_t*^. Here, *k_obs_* is the observed dissociation rate of bound molecules. The observed dissociation rate of bound molecules is the sum of the photobleaching rate, *k_pb_*, and the true dissociation rate, *k_true_*, since both dissociation and photobleaching can result in a trajectory ending. The photobleaching rate is obtained by doing slow SMT under identical settings in Rh30 cell line stably expressing H2B-Halo and extracting the *k_obs_* for H2B-Halo, which rarely dissociates on the timescales measured by SMT. The mean residence time, *τ̄*, is then calculated as 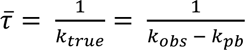:

### Puncta formation characterization

U2OS cells were plated on Mattek dishes (P35G-1.5-14-C, MatTek Corporation) and grown to 80% confluency in low glucose DMEM medium (10-567-022, Fisher Scientific) supplemented with 10% fetal bovine serum and 1% penicillin-streptomycin. Cells were transfected with either PAX3, FOXO1, or P3F bearing a C-terminal HaloTag moiety. 24 hours after transfection, growth media was aspirated, cells washed with 500 uL of 37℃ warmed 1X PBS, then covered with 500 uL of 37℃ warmed growth media containing 200 nM JFX646. Cells were incubated in a 37℃ 5% CO_2_ incubator for 15 minutes. Media was then aspirated, cells washed with 500 uL 1X PBS, then covered with 500 uL warmed low glucose DMEM with 10% fetal bovine serum and 1% penicillin-streptomycin, then placed back into the incubator for 25 minutes. Afterwards, media was aspirated, cells were washed once with 1X PBS, then covered with 1 mL of phenol red-free high glucose DMEM (Fisher Scientific, 31-053-028). Z-stacks of cells were acquired using a Nikon Eclipse Ti2 AX R point-scanning confocal microscope. Maximum intensity slices from each Z-stack were used to calculate coefficients of variation (CV) according to the formula: 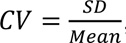, where intensity is the pixel intensity of the nucleus.

### LacO array assay

U2OS-A338 cells^29^ were cultured on ethanol-cleaned coverslips in a 12-well plate (25-106MP, Genesee) with 1 mL low glucose DMEM medium (10-567-022, Fisher Scientific) supplemented with 10% fetal bovine serum and 1% penicillin-streptomycin per well. At 80% confluency, cells were transfected with both EYFP-IDR-LacI-NLS and mCherry-IDR plasmids. After overnight incubation, media was aspirated and cells were gently washed with 1 mL of 1X PBS. After aspirating the PBS cells were fixed to coverslips by incubating in 250 uL of 4% paraformaldehyde (15710-S, Electron Microscopy Sciences) for 15 mins at room temperature. After fixation, PFA was aspirated, then cells were covered with 1X PBS and rocked on a digital lab rocker for 5 minutes. This was repeated twice for a total of three washes. After the final wash, 1X PBS was aspirated, and coverslips were mounted on imaging slides using VECTASHIELD antifade mounting medium (H-1000-10, Vector Laboratories) and imaged on a Nikon Ti-2 Eclipse. Z-stacks were collected of cells clearly demonstrating localization of EYFP-IDR-LacI-NLS at the LacO array and co-expression of the mCherry-IDR plasmid.

### Dual-luciferase reporter assay

HEK293T cells were grown in 24-well plates (25-107MP, Genesee) under high glucose DMEM medium (10-566-024, Fisher Scientific) supplemented with 10% fetal bovine serum and 1% penicillin-streptomycin. At 80% confluency, all wells were transfected with either a firefly luciferase reporter plasmid containing six repeats of the PAX3-responsive binding element PRS9 (6xPRS9)^30^ upstream of a minimal SV40 promoter, or a reporter bearing no upstream binding site (pGL3). All wells received pRL-TK Renilla reporter plasmid and the relevant transcription factor (TF) plasmid (or an empty vector with an identical backbone as a control). DNA mass was kept constant by addition of pUC19 plasmid. After overnight incubation, media was aspirated, and cells were lysed using Passive Lysis Buffer (PLB) (E1910, Promega) according to manufacturer’s instructions. Lysates were diluted in 1X PLB for final analyte concentrations of 10% in 100 uL of mixture. 25 uL per sample were plated across four wells of a 96-well plate (CLS3693, Millipore Sigma). Firefly and Renilla luciferase activities were measured with the Dual-Luciferase Reporter Assay System (E1960, Promega) following the manufacturer’s instructions. The firefly luciferase activity was normalized to the *Renilla* luciferase activity to control for transfection efficiency. The relative firefly luciferase activity reflects transactivation capacity of the tested transcription factor at the PRS9-driven promoter.

### Soft agar colony formation assay

Rh30 cells with or without a HaloTag introduced to endogenous P3F-Halo knock-in cells were suspended in 0.4% SeaPlaque GTG agarose (Fisher, BMA50111) in 1X RPMI (12200036, ThermoFisher) media containing 10% fetal bovine serum at a density of 2 x 10^4^ per well in a 12-well plate atop a 1 mL layer of 0.8% SeaPlaque GTG agarose in 1x RPMI. Cells were cultured at 37°C with 5% CO_2_ for 14 days, then colonies were imaged using a Leica DM IL LED Inverted Laboratory Microscope

### Poly-HEMA proliferation assay

The assay procedure was adapted from previous published protocol^37,38^. Briefly, poly(2-hydroxyethyl methacrylate) (poly-HEMA) was dissolved to 15 mg/mL by adding 1.5 g to a mixture of 95 mL absolute ethanol and 5 mL deionized water and stirring continuously at 65 °C for 4 h. 200 µL of this solution was dispensed into each well of a 24-well plate. Plates were left covered in a humidified 37 °C incubator for a minimum of 24 h. Every well was inspected by brightfield microscopy to confirm an even, continuous coating; wells showing gaps or ridges were not used. Wild-type Rh30 and P3F Halo knock-in Rh30 cells were seeded onto poly-HEMA-coated wells at 3 × 10^4^ cells per well in 1 mL of growth media and maintained at 37 °C in 5% CO_2_ for 48 h. At 48 h, cells were collected, and viable cells were counted by trypan blue exclusion on a Bio-Rad TC20 automated cell counter (1450102, Bio-Rad) according to the manufacturer’s instructions.

### Enrichment of biotinylated proteins and LC–MS/MS sample preparation

In PhaseID, HEK293T cells were treated according to the specific experimental design, then cells were harvested by centrifugation at 200 × g for 5 min at 4°C and washed once with PBS. Cell pellets were lysed in EasyPep lysis buffer (A45735, Thermo Fisher) supplemented with nuclease and protease inhibitor (90051, Fisher Scientific), followed by gentle shaking at 4°C for 15 min. Lysates were clarified by centrifugation at 14,000 × g for 10 min at 4°C, and protein concentrations were determined by Pierce BCA assay kit (23227, Fisher Scientific). For each sample, 2 mg of total protein was normalized in 950 μL lysis buffer supplemented with protease inhibitor. Streptavidin beads were washed twice with lysis buffer prior to incubation with normalized lysates. For each sample, 50 μL of beads were incubated with 2 mg of total protein in 950 μL lysis buffer for 2 h at room temperature with rotation. Beads were then collected using a magnetic rack. Then beads were washed sequentially with lysis buffer, 1 M KCl, 50 mM HEPES (pH 8.0), 2 M urea in 10 mM Tris-HCl (pH 8.0), and 50 mM HEPES (pH 8.0). For on-bead digestion, bead-bound proteins were denatured with 8 M urea and reduced with 500 mM TCEP at 37°C for 20 min with shaking. Cysteines were alkylated with 500 mM 2-chloroacetamide at 37°C for 15 min. Proteins were first digested with Lys-C for 4 hours at 37°C. The urea concentration was then diluted to approximately 2 M with 50 mM HEPES (pH 8.0), followed by the addition of CaCl₂ and trypsin. Samples were further digested at 37°C with shaking overnight. Peptide samples were acidified with trifluoroacetic acid to a final concentration of approximately 0.5% and desalted using Pierce C18 spin columns (89873, Thermo Fisher Scientific) according to the manufacturer’s instructions. Briefly, columns were conditioned with 50% acetonitrile and equilibrated with 5% acetonitrile/0.5% TFA. Acidified peptide samples were loaded onto the resin, washed with 5% acetonitrile/0.5% TFA, and eluted twice with 70% acetonitrile/0.2% formic acid into low-protein-binding tubes. Eluted peptides were dried by vacuum centrifugation and stored at −20°C. Immediately before LC–MS/MS analysis, dried peptides were resuspended in 0.1% formic acid, aliquoted into sample vials, and analyzed by LC–MS/MS.

### LC-MS/MS data acquisition

LC-MS/MS data were acquired in data-independent acquisition (DIA) mode using a Vanquish Neo UHPLC system coupled to an Orbitrap Astral mass spectrometer (Thermo Fisher Scientific). 20% of peptides were separated on an Aurora UHPLC column (25 cm x 75 µm, 1.7 µm C18, AUR4-25075C18-XT, Ion Opticks) in a 25-min gradient. The gradient was composed of 1-4% B (0.1 min, 0.45 uL/min), 4-12 % B (1.8 min, 0.45 uL/min), 12% B (0.1 min, 0.2 uL/min), 12-22.5% B (10 min, 0.2 uL/min), 22.5-40% B (7.5 min, 0.2 uL/min), 40-99% B (2.5 min, 0.3uL/min) and 99% B (3 min, 0.3 uL/min); mobile phase A: 0.1% formic acid (FA, A11750, Fisher Scientific) in water (Optima LC-MS grade, W6212, Fisher Scientific); mobile phase B: 80% acetonitrile (ACN, A9554, Fisher Scientific) and 0.1% FA. The Orbitrap Astral MS was operated at a full MS resolution of 240,000 with a full scan range of 380–980 m/z. The full MS AGC was set to 500%, IT was set to 5 ms and RF lens was set to 40. MS/MS scans were recorded with a 2 Th isolation window and 3.5 ms maximum ion injection time. The normalized AGC target was set to 500% and the isolated ions were fragmented using HCD with 25% NCE. RAW files were processed using the CHIMERYS intelligent search algorithm with Inferys 4.7.0 fragmentation prediction (version 4.0, MSAID GmbH) in the Proteome Discoverer (version 3.2, Thermo Fisher Scientific) against the UniProt human proteome Swiss-Prot database (UP000005640, 2023 version, 20,411 entries). Trypsin was set as the digestion enzyme, allowing a maximum of 2 missed cleavages. Dynamic modifications were set to oxidation on methionine (M). Carbamidomethylation on cysteine residues (C) was set as a fixed modification. Peptides between 7 and 30 amino acids were considered and the false discovery rate (FDR) for peptide spectra matches (PSMs) identification was set to 1%. Quantification type was set to MS2 Apex. The mass spectrometry proteomics data have been deposited to the ProteomeXchange Consortium via the PRIDE partner repository^110^ with the dataset identifier PXD077941.

### LC-MS/MS data analysis

To correct for differences in TurboID expression and labeling between samples, protein abundances in Proteome Discoverer were normalized to the abundance of TurboID itself within each group (Specific Protein Amount normalization mode). Normalized protein-level abundances were exported and analyzed in R (v4.5.2) with the DEP2 package (v0.5.28.2)^111^. Each protein group was given a unique identifier from its gene symbol, falling back to UniProt accession where the symbol was missing or duplicated. Abundances were log2-transformed and loaded into a SummarizedExperiment object. We kept proteins with no more than one missing value in at least one condition (filter_se, thr = 1), meaning they were quantified in at least 2 of 3 replicates of at least one condition. Missing values were treated as missing not at random and imputed with a deterministic minimum (impute, fun = “MinDet”). This replaces missing values in each sample with a low quantile (q = 0.01) of that sample’s observed abundances. Differential enrichment was tested with limma moderated t-tests (test_diff). P values were adjusted by the Benjamini–Hochberg method. Nuclear protein filtering using the Human Protein Atlas database was performed and proteins with an adjusted p < [0.05] and |log2 fold change| ≥ 0.58 were called significantly enriched or depleted.

### Protein sequence feature analysis

Protein sequences were downloaded from Uniprot. IDRs were predicted using Metapredict V3^112^, AIUpred^113^ and MobiDB^114^. We extracted the IDRs using the AIUpred and metapredict thresholds of 0.5. For each IDR within the protein, we calculated many sequence features. Each feature is compared with the distribution of that feature for all IDRs in the human IDRome as reference in the respective software. For each compositional feature, a *z*-score is computed as the signed deviation of the feature from the mean of the distribution, referenced to the standard deviation of the distribution. For each sequence feature, we tested whether that sequence feature was over/underrepresented in the IDRs of the enriched proteins when compared to IDRs of all other proteins in the nucleus using a Welch’s t-test. We calculated the fraction of each amino acid and types of amino acids (hydrophobic, charged, etc.). We calculated other sequence features using localcider^78^, finches^115^, and sparrow (https://github.com/idptools/sparrow). Many of those features were either redundant with those we reported or not significant. Finally, we downloaded NARDINI+^116^ features from the NARDINI+_from_accession google collab notebook (https://colab.research.google.com/drive/15O00GXapuDmD8AijSvkFfRm2fo0xgFPv#scrollTo=DNWtoXwYr71X) found on github. Note: NARDINI+ predicts IDRs using MobiDB^114^. Phase separation propensity was predicted with ParSe^117^. We performed a Welch’s t-test between features of IDRs in enriched proteins and all nuclear IDRs not enriched in the condensate. P-values were corrected with the Benjamini-Hochberg procedure. All code to perform the analysis can be found at github (https://github.com/claireleblanc/P3F_sequence_feature_analysis.git).

### RNA sequencing and analysis

Total RNA was extracted using Direct-zol RNA miniprep kit (R2051, Zymo Research) from quadruplicate samples for each group and sent for RNA sequencing (Plasmidsaurus). The results were analyzed by Plasmidsaurus web tool. Specifically, quality of the fastq files was assessed using FastQC (v0.12.1)^118^. Reads were then quality filtered using fastp (v0.24.0)^119^ with poly-X tail trimming, 3’ quality-based tail trimming, a minimum Phred quality score of 15, and a minimum length requirement of 50 bp. Quality-filtered reads were aligned to the reference genome using STAR aligner (v2.7.11)^120^ with non-canonical splice junction removal and output of unmapped reads, followed by coordinate sorting using samtools (v1.22.1)^121^. PCR and optical duplicates were removed using UMI-based deduplication with UMIcollapse (v1.1.0)^122^. Alignment quality metrics, strand specificity, and read distribution across genomic features were assessed using RSeQC (v5.0.4)^123^ and Qualimap (v2.3)^124^, with results aggregated into a comprehensive quality control report using MultiQC (v1.32)^125^. Gene-level expression quantification was performed using featureCounts (subread package v2.1.1)^126^ with strand-specific counting, multi-mapping read fractional assignment, exons and three prime UTR as the feature identifiers, and grouped by gene_id. Final gene counts were annotated with gene biotype and other metadata extracted from the reference GTF file. Sample-sample correlations for sample-sample heatmap and PCA were calculated on normalized counts (TMM, trimmed mean of M-values)^127^ using Pearson correlation. Differential expressions were done with edgeR (v4.0.16)^128^ using standard practice including filtering for low-expressed genes with edgeR::filterByExpr^129^ with default values. Functional enrichment is performed using gene set enrichment analysis^81^ with gseapy (v0.12)^130^ using the MSigDB Hallmark gene set^131^. The RNA-sequencing data generated in this study were deposited to the Gene Expression Omnibus (GEO) database under accession number GSE359745.

### Statistical tests

The data were analyzed using GraphPad Prism 9. All data were obtained from at least three independent biological replicates unless specified. An unpaired two-tailed t-test was used for two-group comparisons and a one-way or two-way analysis of variance (ANOVA) with Dunnett’s multiple-comparison test was used for multigroup comparisons (****, p < 0.0001; ***, P < 0.001; **, P < 0.01; *, P < 0.05; ns, not significant) unless specified. As indicated in the figures, legends and main text, n represents the number of experiments, the number of cells or the analyzed hubs. Bar plots show the mean with error bars representing the standard error of mean (s.e.m.). Violin plots show the upper and lower adjacent values, interquartile range and the median.

