## Supplementary figures and figure captions for "Neomorphic PAX3::FOXO1 Hubs Suppress Myogenic and Activate Oncogenic Gene Expression in Alveolar Rhabdomyosarcoma"

### Supplementary Figure S1

A

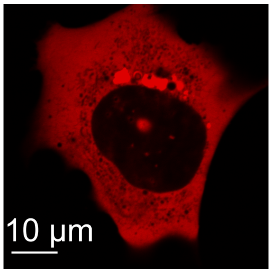


B

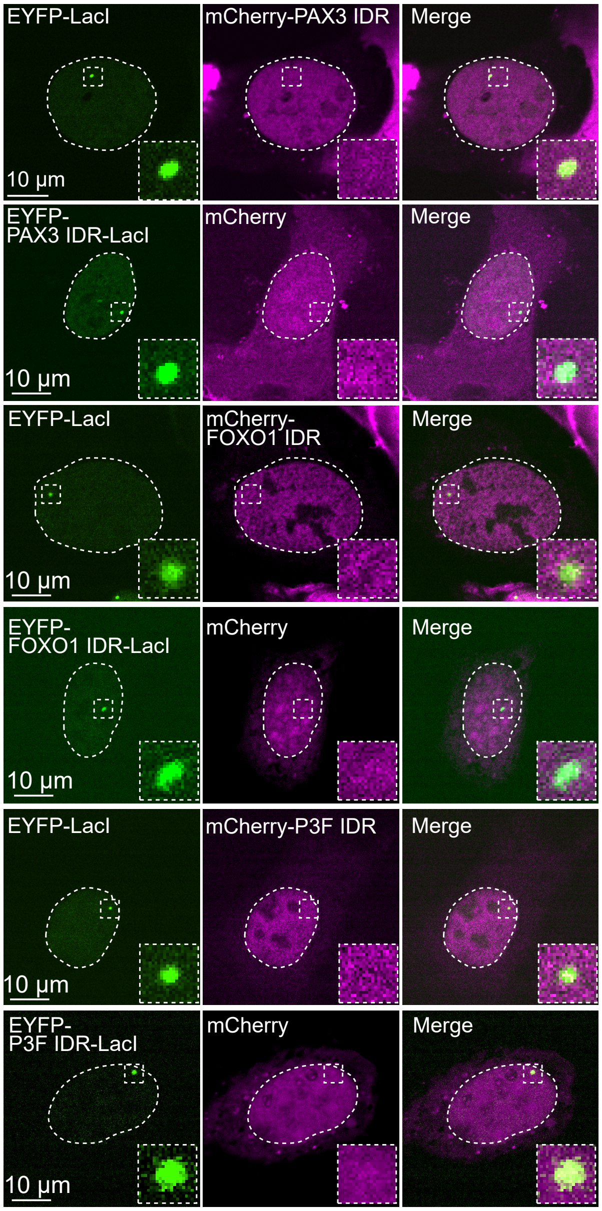

**Supplementary figure S1 related to figure 1**

(A) Representative confocal fluorescence images of U2OS cells expressing Halo-tagged FOXO1. Cells were stained with the 200 nM HaloTag ligand JFX646.

(B) Representative confocal fluorescence images of control conditions from the LacO array assay (**Figure 1G**) examining non-specific interactions of the PAX3, FOXO1, and P3F IDRs with LacI and mCherry.

### Supplementary Figure S2

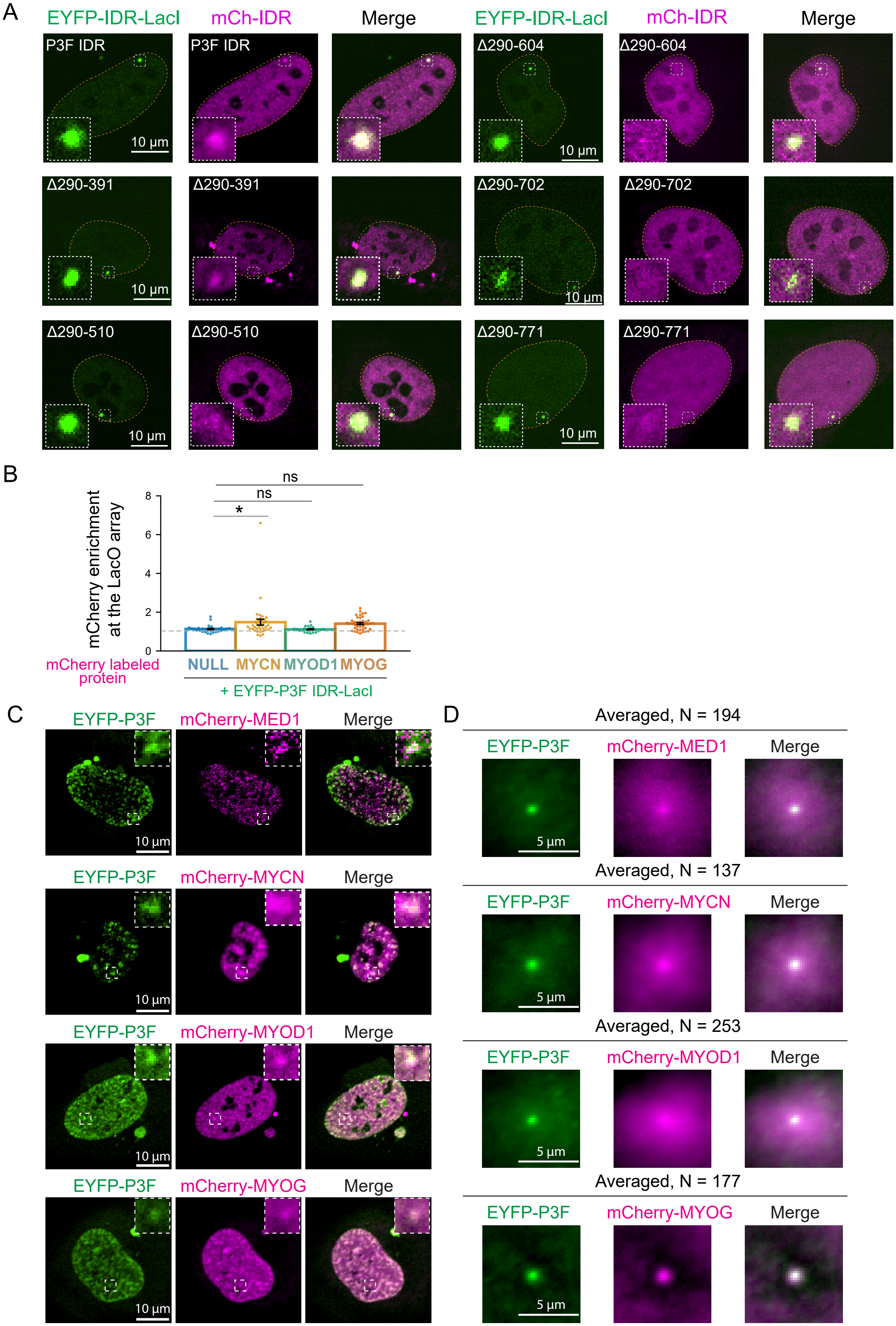

#### Supplementary figure S2 related to figure 2

(A) Representative confocal fluorescence images from the LacO array assay (**Figure 2B**) examining homotypic interactions of the P3F IDR truncated variants.

(B) Quantification of mCherry enrichment at the LacO array in the assay measuring heterotypic interactions between P3F IDR and specific transcription factors. Data are represented as mean ± S.E.M.. Number of cells analyzed for each condition, from left to right, $N = 30, 38, 23$ and $42$. Statistical significance was assessed by one-way ANOVA followed by Dunnett’s multiple-comparisons test. *, $p < 0.05$; ns, not significant.

(C) Representative confocal fluorescence images showing colocalization between P3F and proteins of interest. EYFP-tagged P3F and each mCherry-tagged protein were co-expressed in U2OS cells. Insets show a single P3F punctum and enrichment of the mCherry-tagged protein at the punctum.

(D) Averaged two-color images centered on individual P3F puncta from cells imaged as in (C). Each mCherry-tagged protein was enriched at EYFP-P3F puncta. N indicates the number of puncta analyzed in each experiment.

### Supplementary Figure S3

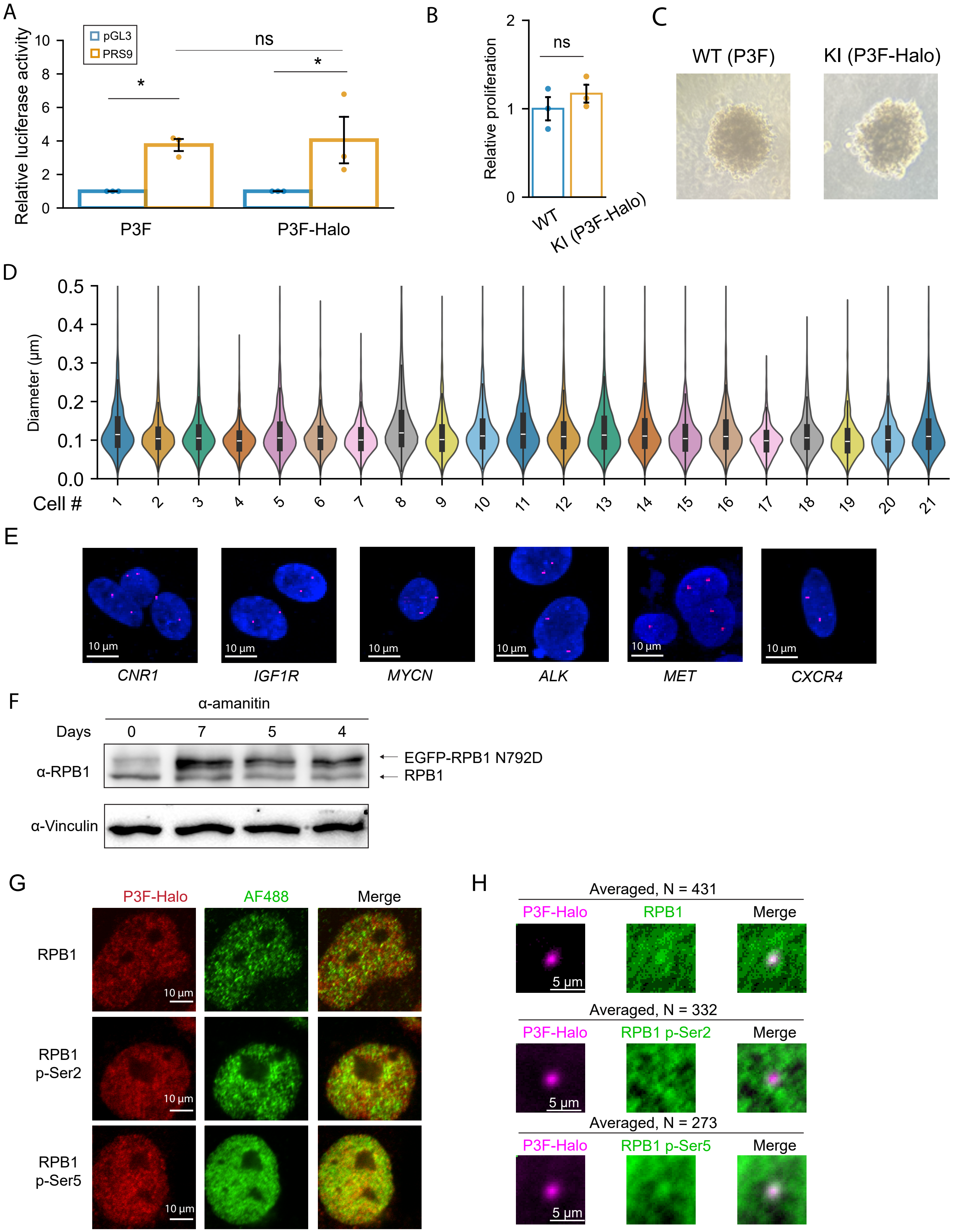

### Supplementary figure S3 related to figure 3

(A) Dual-luciferase reporter assay comparing the transactivation abilities of wild-type P3F and C-terminally Halo-tagged P3F. For each P3F variant, luciferase activity from the P3F-responsive PRS9 reporter was normalized to that from the control pGL3 reporter, which lacks a P3F binding sequence. Data from 3 biological replicates are represented as mean normalized value ± S.E.M.. Statistical significance was assessed by two-way ANOVA followed by uncorrected Fisher’s LSD test. *, $p < 0.05$; ns, not significant.

(B) PolyHEMA proliferation assay comparing anchorage-independent growth of wild-type Rh30 (WT) and P3F-Halo knock-in Rh30 (KI) cells. Data from 3 biological replicates are represented as mean normalized value ± S.E.M.. Statistical significance was assessed by two-sided Student’s t-test. ns, not significant.

(C) Representative images of colony formation by wild-type Rh30 (WT) and P3F-Halo knock-in Rh30 (KI) cells in soft agar.

(D) Distribution of P3F punctum diameters derived from PALM images of 21 cells. Effective punctum diameters were determined by clustering the photoblinking-corrected localizations using DBSCAN. Violin plots indicate the median, interquartile range, and upper and lower adjacent values.

(E) Validation of DNA FISH probes in the normal human bone marrow stromal cell line HS-5. Each gene showed two DNA FISH puncta per cell nucleus.

(F) Western blot validating stable expression of EGFP-RPB1 (N792D) in P3F-Halo knock-in Rh30 cells. Cells stably expressing EGFP-RPB1 (N792D) were generated using a PiggyBac/Transposase system and treated with 1 µg/mL α-amanitin for the indicated number of days to deplete endogenous RPB1 and select for EGFP-RPB1 (N792D) expression. Vinculin served as a loading control.

(G) Immunofluorescence images to detect enrichment of endogenous RPB1 or RPB1 phosphorylated at Ser2 or Ser5 of the CTD repeats (p-Ser2 or p-Ser5) at endogenous P3F hubs. P3F-Halo knock-in Rh30 cells were labeled with 200 nM HaloTag ligand JFX646 and stained with specific primary antibodies followed by Alexa Fluor 488 (AF488)-conjugated secondary antibodies.

(H) Averaged two-color images centered on individual P3F-Halo hubs from cells imaged as in (G). AF488 signals showed enrichment of RPB1 and RPB1 p-Ser5, but not RPB1 p-Ser2, at P3F hubs. N indicates the number of P3F hubs analyzed in each experiment.

### Supplementary Figure S4

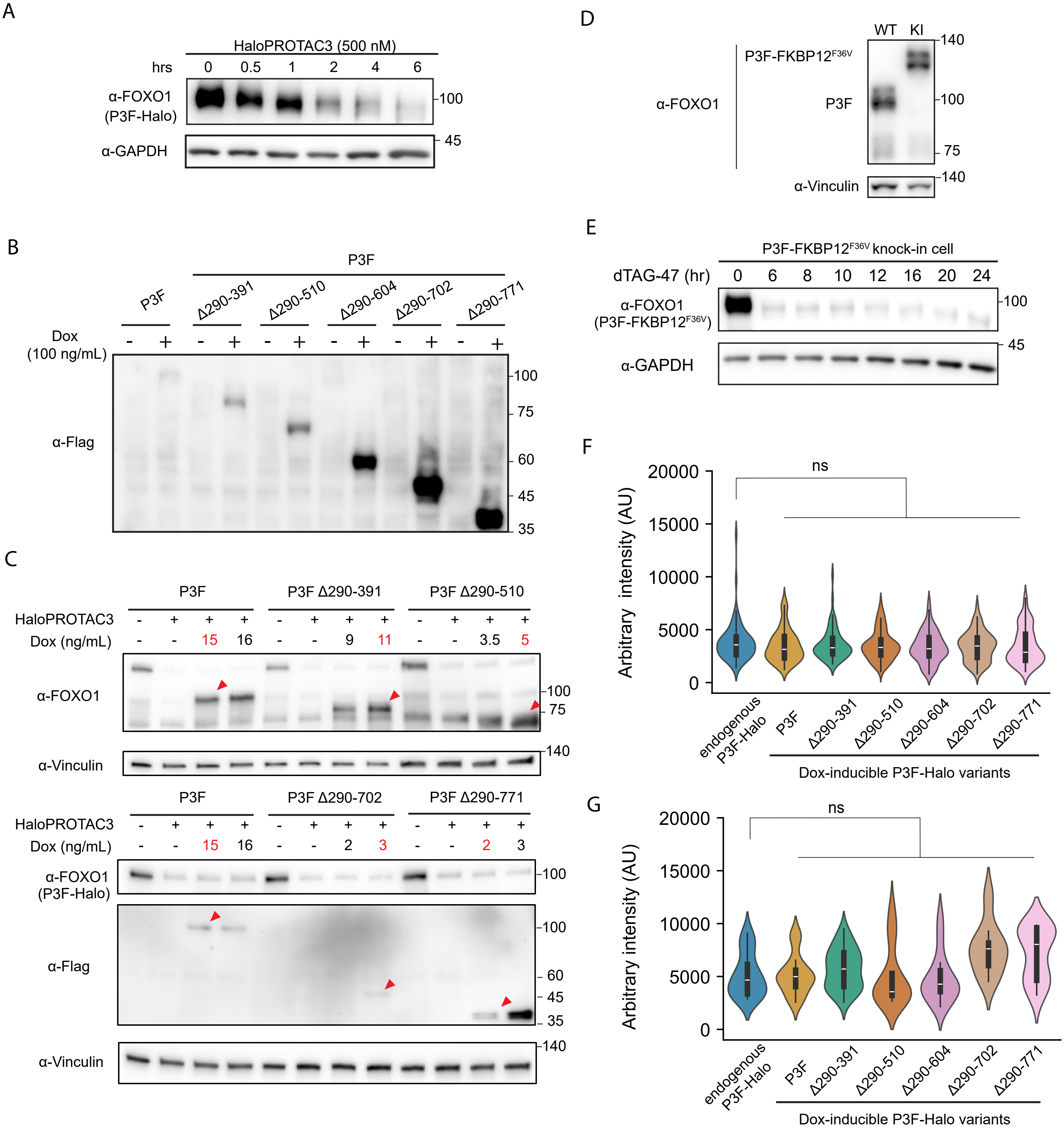

#### Supplementary figure S4 related to figure 4

(A) Western blot confirming degradation of endogenous P3F-Halo by HaloPROTAC3. P3F-Halo knock-in Rh30 cells were treated with 500 nM HaloPROTAC3 for the indicated durations. P3F-Halo levels were assessed using a FOXO1 antibody. GAPDH served as a loading control.

(B) Western blot evaluating doxycycline-inducible expression of P3F IDR-truncated variants in P3F-Halo knock-in Rh30 cells. Cells stably expressing different Flag-tagged P3F IDR-truncated variants were treated (+) or not treated (-) with 100 ng/mL doxycycline for 48 hours. Variant expression levels were assessed using a Flag antibody.

(C) Doxycycline titration to induce P3F IDR-truncated variants at levels comparable to endogenous P3F-Halo in Rh30 cells while minimizing endogenous P3F level. P3F-Halo knock-in cells expressing doxycycline-inducible P3F variants were treated with the indicated doxycycline concentrations for 48 hours, and 500 nM HaloPROTAC3 was added 6 hours before harvest. Expression of full-length P3F and P3F variants Δ290-391 and Δ290-510 was assessed using a FOXO1 antibody and compared with endogenous P3F-Halo levels (upper panel). Red font indicates the doxycycline concentrations needed to achieve near-endogenous expression, and red arrows indicate the corresponding bands. Because the shorter variants Δ290-702 and Δ290-771 were not detected by the FOXO1 antibody, their expression was assessed using a Flag antibody and compared with exogenously expressed full-length P3F whose expression had been calibrated to the endogenous level (lower panel). Variant Δ290-604 is not shown because its band overlapped with a non-specific band at approximately 60 kDa. A doxycycline concentration of 4 ng/mL, intermediate between the optimized concentrations for Δ290-510 and Δ290-702, was used to induce Δ290-604 expression. Vinculin served as a loading control.

(D) Western blot confirming successful $FKBP12^{F36V}$ knock-in (KI) at the endogenous P3F locus in Rh30 cells. The KI clone showed the expected band shift corresponding to the molecular weight of $FKBP12^{F36V}$. Endogenous P3F-$FKBP12^{F36V}$ in KI Rh30 cells was expressed at a level comparable to endogenous P3F in wild-type (WT) Rh30. Vinculin served as a loading control.

(E) Western blot confirming degradation of endogenous P3F-$FKBP12^{F36V}$ by dTAG-47. P3F-$FKBP12^{F36V}$ knock-in Rh30 cells were treated with 500 nM dTAG-47 for the indicated durations. P3F-$FKBP12^{F36V}$ levels were assessed using a FOXO1 antibody. GAPDH served as a loading control.

(F) Expression levels of P3F IDR-truncated variants in the puncta formation propensity assay (**Figure 4F**). P3F-$FKBP12^{F36V}$ knock-in cells expressing doxycycline-inducible, HaloTag-labeled P3F variants were treated with doxycycline for 48 hours and 500 nM dTAG-47 for 6 hours before imaging. Cells were stained with 200 nM JFX646 HaloTag ligand. P3F variant expression levels were quantified using the mean nuclear JFX646 fluorescence intensity. Violin plots indicate the median, interquartile range, and upper and lower adjacent values. Doxycycline concentrations were titrated for each variant to achieve expression levels comparable to endogenous P3F-Halo in P3F-Halo knock-in cells. Number of cells analyzed for each condition, from left to right, N = 72, 78, 63, 67, 66, 61 and 57. Statistical significance was assessed by one-way ANOVA followed by Dunnett’s multiple-comparisons test. ns, not significant. AU, arbitrary intensity.

(G) Expression levels of P3F IDR-truncated variants in single-molecule tracking experiments (**Figure 4G**). P3F-$FKBP12^{F36V}$ knock-in cells expressing doxycycline-inducible, HaloTag-labeled P3F variants were treated with doxycycline for 48 hours and 500 nM dTAG-47 for 6 hours before imaging. Cells were stained with HaloTag ligands JFX549 and PA-JF646 at 100 nM and 20 nM, respectively. P3F variant expression levels were quantified using the mean nuclear JFX549 fluorescence intensity. Violin plots indicate the median, interquartile range, and upper and lower adjacent values. Doxycycline concentrations used to induce P3F variant expression were the same as those used in (F). Number of cells analyzed for each condition, from left to right, N = 13, 22, 23, 15, 20, 19 and 16. Statistical significance was assessed by one-way ANOVA followed by Dunnett’s multiple-comparisons test. ns, not significant. AU, arbitrary intensity.

### Supplementary Figure S5

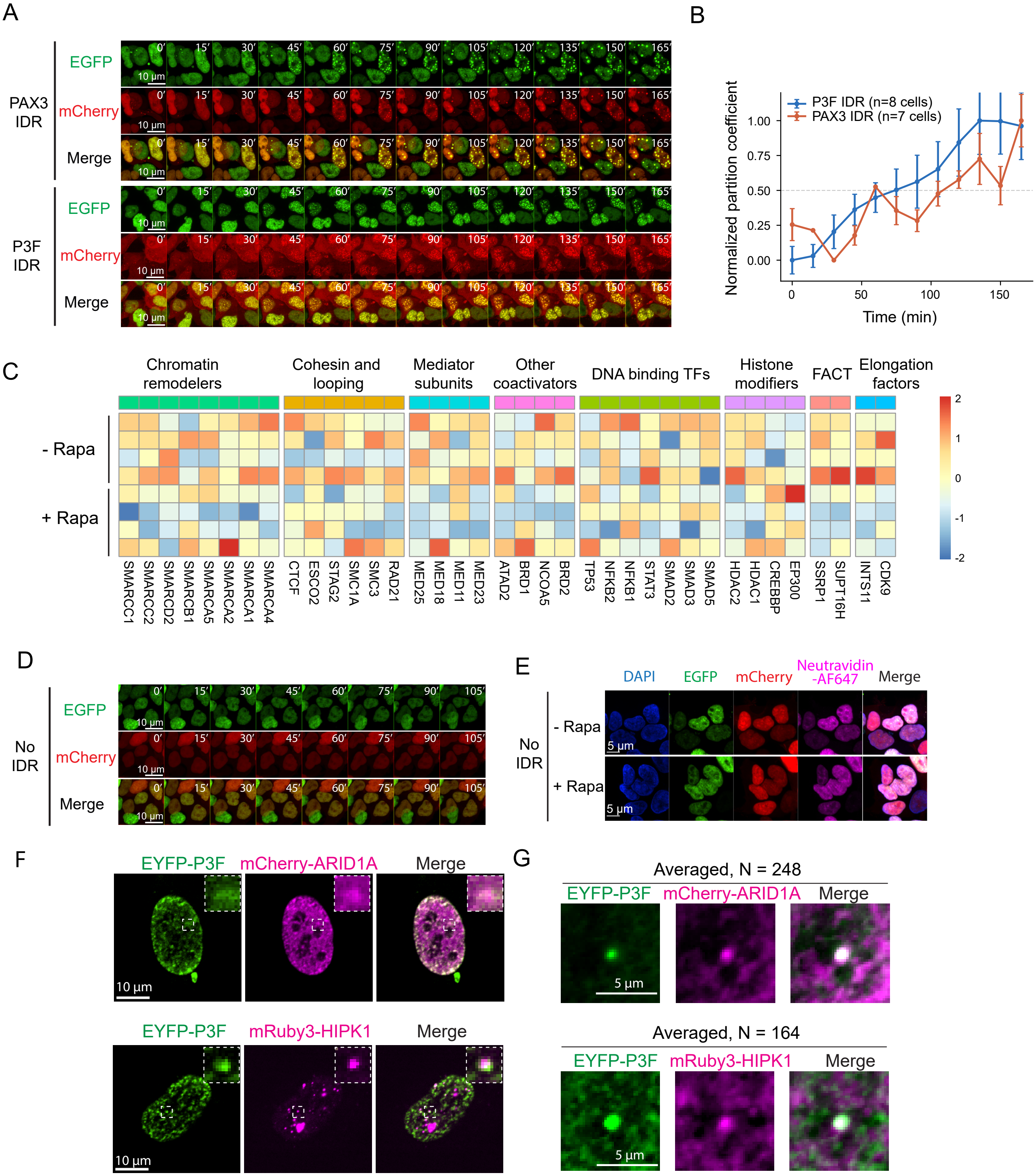

#### Supplementary figure S5 related to figure 5

(A) Representative time-course fluorescence images from PhaseID experiments showing induction of PAX3 IDR and P3F IDR condensates in HEK293T cells following addition of 500 nM rapalog at time zero (0’). The EGFP-labeled core and mCherry-labeled bait containing the PAX3 IDR or P3F IDR are shown in green and red, respectively.

(B) Quantification of puncta formation over time from the cell images shown in (A). Partition coefficients were calculated from the mCherry channel images and normalized to the value at the final measured time point. Data are presented as mean ± S.D. at each time point.

(C) Heatmap showing the abundance change of transcriptional regulators enriched in P3F IDR condensates following rapalog (Rapa) treatment in PAX3 IDR PhaseID. The color scale represents protein abundance z-scores, calculated for each protein by subtracting its mean abundance across all samples from its abundance in each sample and dividing by the standard deviation across all samples. Each row represents an individual mass spectrometry replicate.

(D) Representative time-course fluorescence images from “no IDR” control PhaseID experiment showing no detectable condensate formation in HEK293T cells following addition of 500 nM rapalog at time zero (0’). The EGFP-labeled core and mCherry-labeled bait lacking an IDR are shown in green and red, respectively.

(E) Representative fluorescence images from no IDR control PhaseID experiment showing no detectable condensate formation in HEK293T cells following 2 hours of treatment with 500 nM rapalog (Rapa). DAPI staining was used to visualize nuclei. The EGFP and mCherry channels show the PhaseID core and bait constructs, respectively. Staining with AF647-conjugated neutravidin confirmed that biotinylation was broadly distributed throughout the nucleoplasm.

(F) Representative confocal fluorescence images showing colocalization between P3F and PhaseID-identified interaction partners of the P3F IDR, ARID1A and HIPK1. EYFP-tagged P3F and mCherry-tagged ARID1A or mRuby3-tagged HIPK1 were co-expressed in U2OS cells. Insets show a single P3F punctum and enrichment of ARID1A or HIPK1 at the punctum.

(G) Averaged two-color images centered on individual P3F puncta from cells imaged as in (F). ARID1A and HIPK1 were both enriched at EYFP-P3F puncta. N indicates the number of puncta analyzed in each experiment.

### Supplementary Figure S6

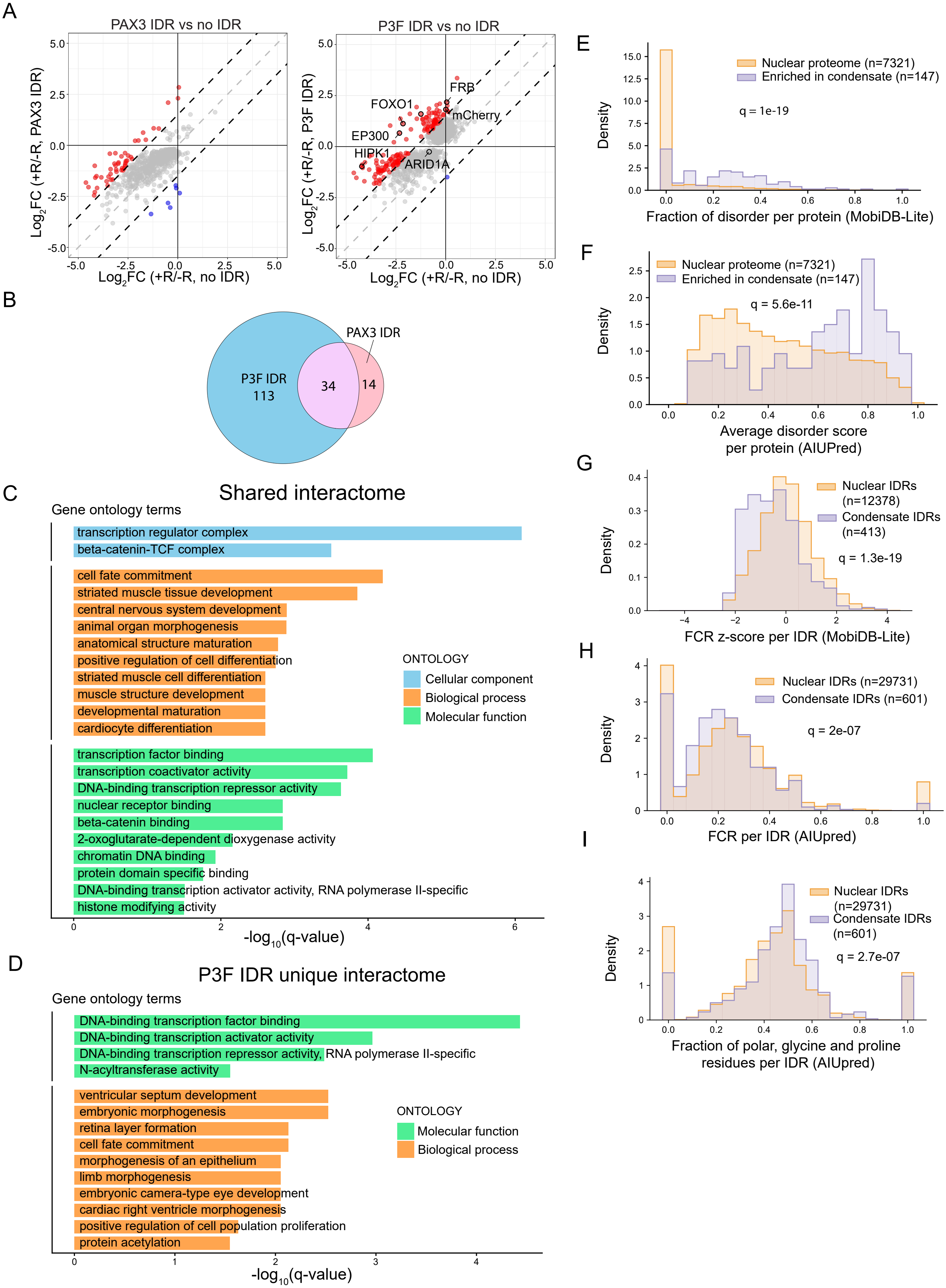

#### Supplementary figure S6 related to figure 5

(A) Comparison of protein fold changes measured by PAX3 IDR or P3F IDR PhaseID with those measured by the no IDR control PhaseID. Each dot represents one protein. The y-axis shows the $\log_2$ fold change ($\log_2$FC) after versus before rapalog addition (+R/-R) in PAX3 IDR or P3F IDR PhaseID, whereas the x-axis shows the corresponding $\log_2$FC in the no IDR control PhaseID. Proteins above the gray diagonal region show specific IDR-dependent enrichment in PAX3 IDR or P3F IDR condensates, whereas proteins below the gray region show specific IDR-dependent depletion. The stringent cutoffs indicated by the black dashed lines, $|\log_2\text{FC(PAX3 IDR)} - \log_2\text{FC(no IDR)}| > 1.5$ (left) and $|\log_2\text{FC(P3F IDR)} - \log_2\text{FC(no IDR)}| > 1.5$ (right), were used to identify high-confidence IDR-dependent hits. Bait components and several validated P3F IDR interaction partners are labeled in the P3F IDR PhaseID plot (right).

(B) Venn diagram showing unique and shared IDR interaction partners identified by P3F IDR and PAX3 IDR PhaseID. Condensate-enriched hits were defined in (A) using the stringent cutoff, $\log_2\text{FC(P3F IDR or PAX3 IDR)} - \log_2\text{FC(no IDR)} > 1.5$. Bait components, including mCherry and FRB, were excluded from the analysis.

(C-D) Gene ontology (GO) analysis of shared (C) and unique (D) IDR interaction partners identified by P3F IDR and PAX3 IDR PhaseID, as shown in (B). GO terms are ranked by $-\log_{10}(\text{q-value})$. Statistical significance was assessed using Fisher’s exact test, and *q* values were calculated using the Benjamini-Hochberg method.

(E-F) Distributions of the fraction of predicted protein disorder (E) and average predicted protein disorder scores (F) for proteins enriched in P3F IDR condensates (purple) and proteins in the nuclear proteome (orange). Condensate-enriched proteins exhibit significantly higher predicted disorder than proteins in the nuclear proteome. Protein disorder was predicted using MobiDB-Lite (E) and AIUPred (F), respectively. Each histogram was normalized such that its total area equals 1, with density calculated as the fraction of proteins within each bin divided by the bin width. Statistical significance was assessed using Welch's t-test, and *q* values were calculated using the Benjamini-Hochberg method.

(G-H) Distributions of the fraction of charged residues (FCR) or z-score of FCR in IDRs for proteins enriched in P3F IDR condensates (purple) versus proteins in the nuclear proteome (orange). IDRs were predicted using MobiDB-Lite (G) and AIUPred (H), respectively. For (G), NARDINI+ was used to calculate a z-score for the sequence feature (see method). Each histogram was normalized such that its total area equals 1, with density calculated as the fraction of proteins within each bin divided by the bin width. Statistical significance was assessed using Welch's t-test, and *q* values were calculated using the Benjamini-Hochberg method.

(I) Distributions of the combined fraction of polar residues, glycine (G) and proline (P) in IDRs for proteins enriched in P3F IDR condensates (purple) versus proteins in the nuclear proteome (orange). IDRs were predicted using AIUPred. Polar residues include S, T, H, N, C and Q. Each histogram was normalized such that its total area equals 1, with density calculated as the fraction of proteins within each bin divided by the bin width. Statistical significance was assessed using Welch's t-test, and $q$ values were calculated using the Benjamini-Hochberg method.

### Supplementary Figure S7

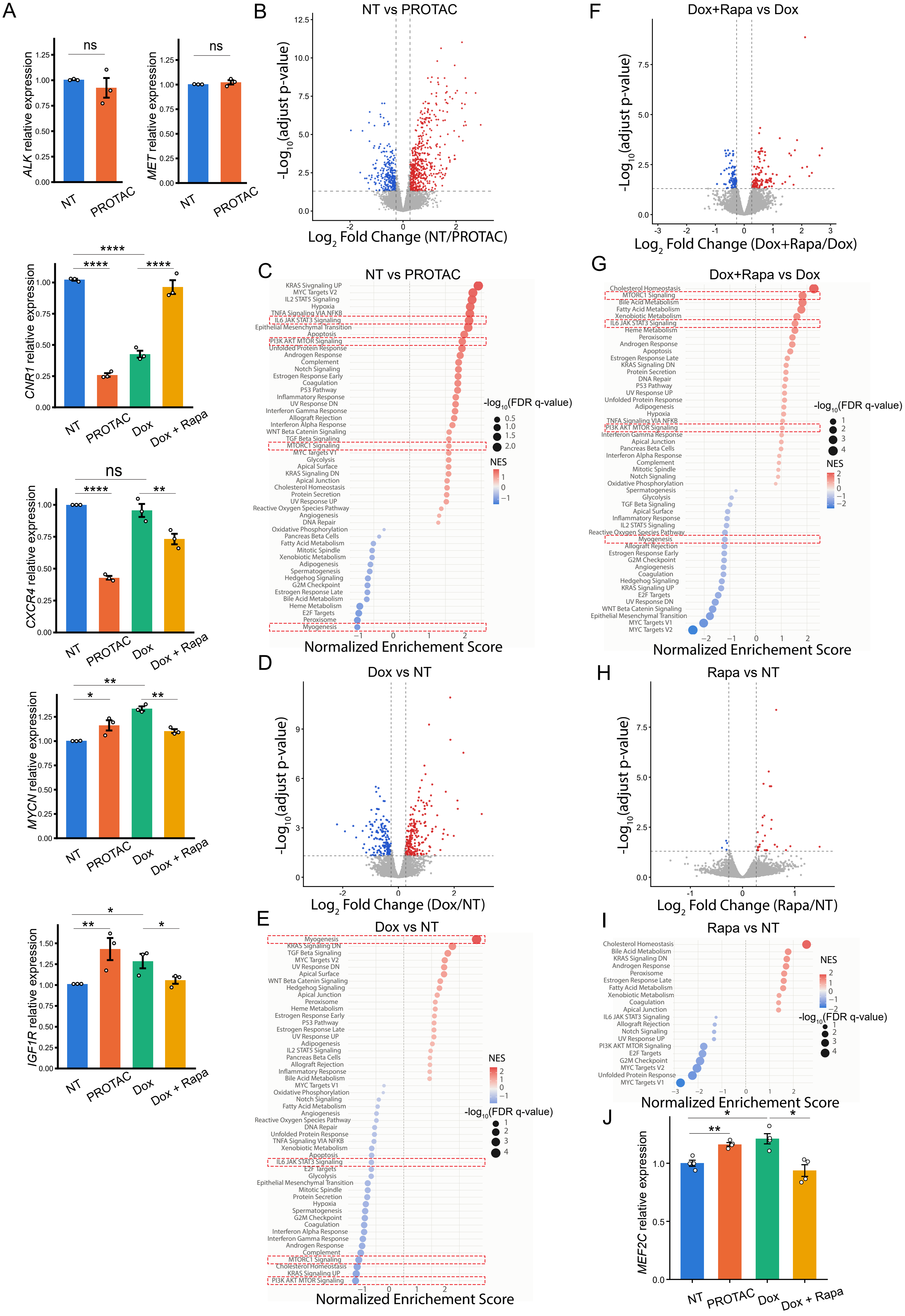

### Supplementary figure S7 related to figure 6

(A) qPCR measurement of P3F target gene transcription in P3F-Halo knock-in Rh30 cells expressing PhasEAmp under different treatment conditions: NT, no treatment; PROTAC, treatment with 500 nM HaloPROTAC3 for 6 hours to degrade endogenous P3F-Halo; Dox, treatment with 100 ng/mL doxycycline for 48 hours to induce P3F IDR overexpression; Dox + Rapa, treatment with 100 ng/mL doxycycline for 48 hours and 500 nM rapalog for 6 hours to induce P3F IDR condensate formation at endogenous P3F hubs. Data from 3 biological replicates are represented as mean ± S.E.M. Statistical significance was assessed by one-way ANOVA followed by Dunnett’s multiple-comparisons test. *, $p < 0.05$; **, $p < 0.01$; ****, $p < 0.0001$; ns, not significant.

(B, D, F, H) Volcano plots showing differentially expressed genes identified by RNA-seq for NT versus PROTAC (B), Dox versus NT (D), and Dox + Rapa versus Dox (F). Treatment conditions are defined in (A). As a control, differentially expressed genes are also identified in P3F-Halo knock-in Rh30 cells expressing PhasEAmp following treatment with 500 nM rapalog for 6 hours (Rapa) versus NT (H). Each dot represents one gene. The x-axis shows the $\log_2$ fold change of NT/PROTAC (B), Dox/NT (D), Dox + Rapa/Dox (F), or Rapa/NT (H), and the y-axis shows $-\log_{10}$ (adjusted p-value). Significantly upregulated and downregulated genes are shown in red and blue, respectively, whereas genes with no significant changes are shown in gray. Statistical significance was assessed using a quasi-likelihood F-test followed by Benjamini-Hochberg correction. Adjusted p-value $< 0.05$ and |fold change| $> 1.2$ were used as significant thresholds.

(C, E, G, I) Gene set enrichment analysis (GSEA) plots showing pathway-associated gene expression changes identified by RNA-seq for NT versus PROTAC (C), Dox versus NT (E), Dox + Rapa versus Dox (G), and Rapa versus NT (I). Treatment conditions are defined in (A) and (H). Pathways are ranked by normalized enrichment score (NES). Enrichment significance was assessed using a permutation-based approach, and q values were calculated using the Benjamini–Hochberg method to correct for multiple testing.

(J) RNA-seq measurement of *MEF2C* expression under the treatment conditions defined in (A). Normalized count per million from RNA-seq reads were used to quantify relative expression levels. Data from 4 biological replicates are represented as mean ± S.E.M. Statistical significance was assessed by one-way ANOVA followed by Dunnett’s multiple-comparisons test. *, $p < 0.05$; **, $p < 0.01$.
